# LLM-mined gut microbiome signatures reveal opposing species-level associations within genera in independent cohorts

**DOI:** 10.64898/2026.12.28.777105

**Authors:** Aleksandra V. Gorelova, Alyamdar Askerov, Elizaveta Fasler-Kan, Petr Hruz, Steffen M. Berger, Natasha S. Barteneva, Piotr Skrzypacz

## Abstract

Gut microbiome studies often report taxa at the genus level or higher, as short-read 16S rRNA amplicons, which cover only one or two hypervariable regions, do not accurately resolve at the species level. We used a large language model (LLM) to extract species-disease associations from the literature, yielding 10,763 species-paper records, of which 1,901 reported the direction of association. We developed signatures for inflammatory bowel disease (IBD), Crohn’s disease, ulcerative colitis, and autism from this dataset without relying on cohort data, and tested them without refitting, in eight independent cohorts (630 samples, three sequencing platforms). To our knowledge, this is the first such evaluation across multiple independent cohorts.

Species within the same genus can show opposite associations with diseases. Such opposing associations within a genus were common and reveal significant discordance, with the genus-level value reflecting the most prevalent species rather than the species with the largest effect. The ability to transfer findings varied with the depth of available literature. The IBD signature successfully distinguished cases from controls in three out of four cohorts (AUROC 0.64 to 0.76), and performs comparably to published cohort-derived panels scored on the same samples. As long-read sequencing becomes the preferred choice for microbiome profiling, microbiome biomarker research should adopt species-level resolution as standard practice. The LLM-based approach can be applied to any disease with a published microbiome literature, and all signatures can be retested as more cohorts with species-level data become available.

## Introduction

The gut microbiome has been linked to an increasing number of conditions, including inflammatory bowel diseases (IBD), autism spectrum disorder (ASD), depression, and Parkinson’s disease. Over the past two decades, numerous case–control studies have identified compositional shifts in gut microbial communities associated with these conditions. In IBD, for example, commonly observed findings include reduced α-diversity, depletion of butyrate-producing bacteria, and expansion of facultative anaerobes, particularly Proteobacteria [*1–2*]. However, only a few of these findings have evolved into reliable biomarker signatures with clearly defined operating characteristics, due to several factors. Disease status accounts for only a part of the variation in microbiota composition; much of which is attributable to geography, medication, diet, and disease activity [*3*]. Many associations reported in the literature are not unique to a single disease but are part of a broader response shared across families of diseases [*4*]. Additionally, reported classifiers often do not perform well when applied to independent cohorts, and effect directions can reverse between studies of the same disease [*4–5*].

A substantial part of this irreproducibility reflects issues related to study design and confounding factors rather than underlying disease biology. This is especially true for gut-brain axis conditions, where cohorts are generally smaller, heterogeneous in diet and medication, and vulnerable to confounding by intestinal transit time and body mass index. One important, overlooked factor is the choice of taxonomic resolution. The predominant method for profiling microbial communities has been amplicon sequencing of 16S rRNA variable regions [*6–7*]. While many shotgun sequencing studies can resolve species, they often report associations at the genus level. This aggregation helps stabilize sparse count matrices [*8*] and enables comparability across studies, though it comes at the expense of phylogenetic resolution [*4*]. Within a single genus, even strains of the same species can differ by 30% or more in their gene content [*9*] and may include both pathogenic and commensal lineages, as seen in *Escherichia coli* and *Bacteroides fragilis* [*10*]. Species within a genus can be equally diverse, differing by thousands of genes. They may occupy distinct metabolic roles and have contrasting clinical implications, such as mucin degraders alongside commensal fermenters or toxin-bearing lineages alongside their avirulent relatives. When strains with opposing associations are combined into a single genus-level feature, their signals can offset each other. As a result, a genus may appear unassociated with a particular condition, even when species-level differences show strongest association. This effect has been rarely quantified for disease signatures, as performing such comparisons requires species-resolved profiles.

A recurring problem when building signatures from microbiota studies is that findings at the genus-level do not always correlate with those at the species level [*11*]. For instance, a meta-analysis found that the genus *Faecalibacterium* was more abundant in individuals with autism [*12*], whereas species-level reports summarized in a recent review have shown that the species *Faecalibacterium prausnitzii* is less abundant [*13*]. A similar pattern can be observed in IBD within a single shotgun cohort: *Roseburia hominis* was depleted in patients, whereas unclassified *Roseburia* spp. were found to be enriched in both Crohn’s disease and ulcerative colitis [*14*]. Many examples of these discrepancies are complicated by variations in sample populations, geography, cohort sizes, and the taxonomic ranks examined [*3*]. Moreover, microbiome literature rarely validates their findings against independent cohorts [*13*]. Furthermore, many studies have only focused on sequencing the V3-V4 region of the 16S rRNA gene, which restricts results to genus-level [*7*], where species with opposite trends balance each other out. Sequencing the full 16S rRNA gene with long-read platforms allows for species-level resolution, making it possible to detect patterns that would otherwise be missed when analyzing only genus-level signatures [*15–16*].

Inflammatory bowel diseases, primarily Crohn’s disease and ulcerative colitis (UC), are chronic inflammatory conditions of the gastrointestinal tract that often relapse. These diseases exhibit distinct intestinal pathology and have well-established, although not fully understood, microbial involvement [*6, 17*]. IBD has generated one of the largest bodies of microbiome marker studies among various disease groups, including specific microbiome signatures that differentiate Crohn’s disease from UC [*18–19*]. For this study we used IBD as our primary test case. In contrast, we examined ASD, a neurodevelopmental disorder with smaller and less consistent body of microbiome literature. ASD is typically diagnosed in childhood based on behavioral criteria rather than on biological markers and is frequently associated with gastrointestinal comorbidity [*13, 20*]. Consequently, IBD serves as a positive control, where a literature-derived signature is expected to transfer, while ASD represents a contrasting case with limited literature.

Both disease families exhibit differences in gut microbial composition, but these differences are larger and more consistent in IBD than in autism [*13, 21*]. IBD associations are reliable across various analysis pipelines and geographic locations [*22*], while changes in ASD microbiome signatures are highly variable across studies [*13*]. Research on ASD typically emphasizes the gut-brain axis, the role of short-chain fatty acids (SCFAs), tryptophan-serotonin metabolism, and neuroinflammation along this axis [*13, 23*]. In contrast, IBD research focuses on the mucosal immune response and the reduction of butyrate-producing bacteria, which are important for breaking down dietary fiber, maintaining and protecting the gut barrier, and producing butyrate, a key energy source for colon cells [*23*].

LLMs (large language models) are increasingly used in microbiome research [*24*] by applying text-based models to the existing literature. Early studies framed the extraction of microbe-disease relationships as a sentence classification task, using transfer learning [*25–26*]. Karkera et al. [*26*] demonstrated that general pre-trained models performed poorly without adaptation but achieved state-of-the-art accuracy after fine-tuning. MINERVA scaled this approach into a comprehensive knowledge graph of microbe-disease associations, built with a fine-tuned LLM [*27*]. This was accomplished through sentence-level classification, although it faced some bias issues in the literature [*28*]. Specifically, for IBD, Liu et al. [*29*] integrated LLM-derived knowledge with in-context learning to classify patients based on microbiome profiles, achieving 73.9% accuracy compared to an XGBoost baseline. In these studies, literature-derived associations were either cataloged or evaluated on a single dataset; they were neither predefined nor tested across independent cohorts and sequencing platforms.

The species-level microbiome literature is growing rapidly as long-read sequencing replaces partial 16S rRNA amplicon-based sequencing, and with it grows the body of evidence available for language-model extraction. Therefore, we developed a pipeline that lets a LLM to extract directional species-level associations between microbes and diseases from the microbiome literature and convert them into disease signatures before analyzing any cohort data. We utilized an LLM to produce 10,763 species-paper records, of which 1,901 carried a disease direction of association, each supported by a verbatim quotation. The two main categories (IBD and autism) were intentionally selected to highlight a contrast in the depth of evidence, as the literature on IBD is significantly more extensive than that on autism. We hypothesized that species-level associations extracted from the literature by an LLM would apply to independent cohorts, where species are resolved through sequencing. The microbiome signatures were established before examining any cohort and were then assessed, without any refitting, across eight independent cohorts, with cohort data not contributing to building the signatures.

We also anticipated that species within the same genus often exhibit opposing disease associations, which means that aggregating data at the genus level could obscure or reverse the signals observed at the species level. Opposing associations within genera were common, and genus-level values tended to reflect the most prevalent species rather than those with the strongest effects. Consequently, aggregating data at the genus level could preserve, cancel, or reverse discriminatory power. The ability to transfer findings was stronger in areas where more microbiome literature exists. As long-read sequencing becomes more widespread, this approach will improve because each new species-resolved study enhances what the pipeline can extract, and each new species-resolved cohort expands what it can test.

## Materials and Methods

### Experimental Design

This study comprised two stages (**Figure 1**): (1) developing microbial biomarker signatures, utilizing LLM-based extraction (via API-query) to identify disease-associations and their directionality; (2) validating these signatures and refining them with machine learning-based improvements in independent, disease-specific cohorts. Validation involved assessing per-patient concordance, calculating the Area Under the Receiver Operating Characteristic curve (AUROC) against a permutation null model, conducting cross-disease specificity checks, and per-species differential abundance. Microbiome-based prediction models have been published for both autism [*30*] and IBD [*31*]. Additionally, two studies have evaluated literature-derived taxa on patient cohorts (*MINERVA [27*]), though each study focused on a single cohort without a null model. Here, the literature signature was applied consistently across eight cohorts and three sequencing platforms. Cohort labels were solely used to score the literature signatures, and not for their construction; each machine learning-based signature was trained using one cohort’s labels and evaluated on the other cohorts for validation and test refinement. Microbiome analyses are reported in accordance with STORMS [*32*] (checklist available in the supplement), while the literature scrape follows PRISMA 2020 guidelines [*33*] (**Figure S1)**. It is important to note that the scrape was conducted for corpus construction purposes rather than a formal systematic review, therefore no risk-of-bias assessment or quantitative synthesis was performed.

The study has two arms - autism and IBD (subdivided into Crohn’s disease and ulcerative colitis (UC)), each with four independent cohorts meeting our inclusion criteria (**Table 1**). Counts are cases/controls as deposited, with exclusions listed in **Table S1**. Six cohorts were obtained from public databases as raw FASTQ reads and were re-analyzed using our in-house pipeline. For the HMP2 and Franzosa 2019, data were derived from the species tables published by their authors without re-analysis.

**Table 1.**
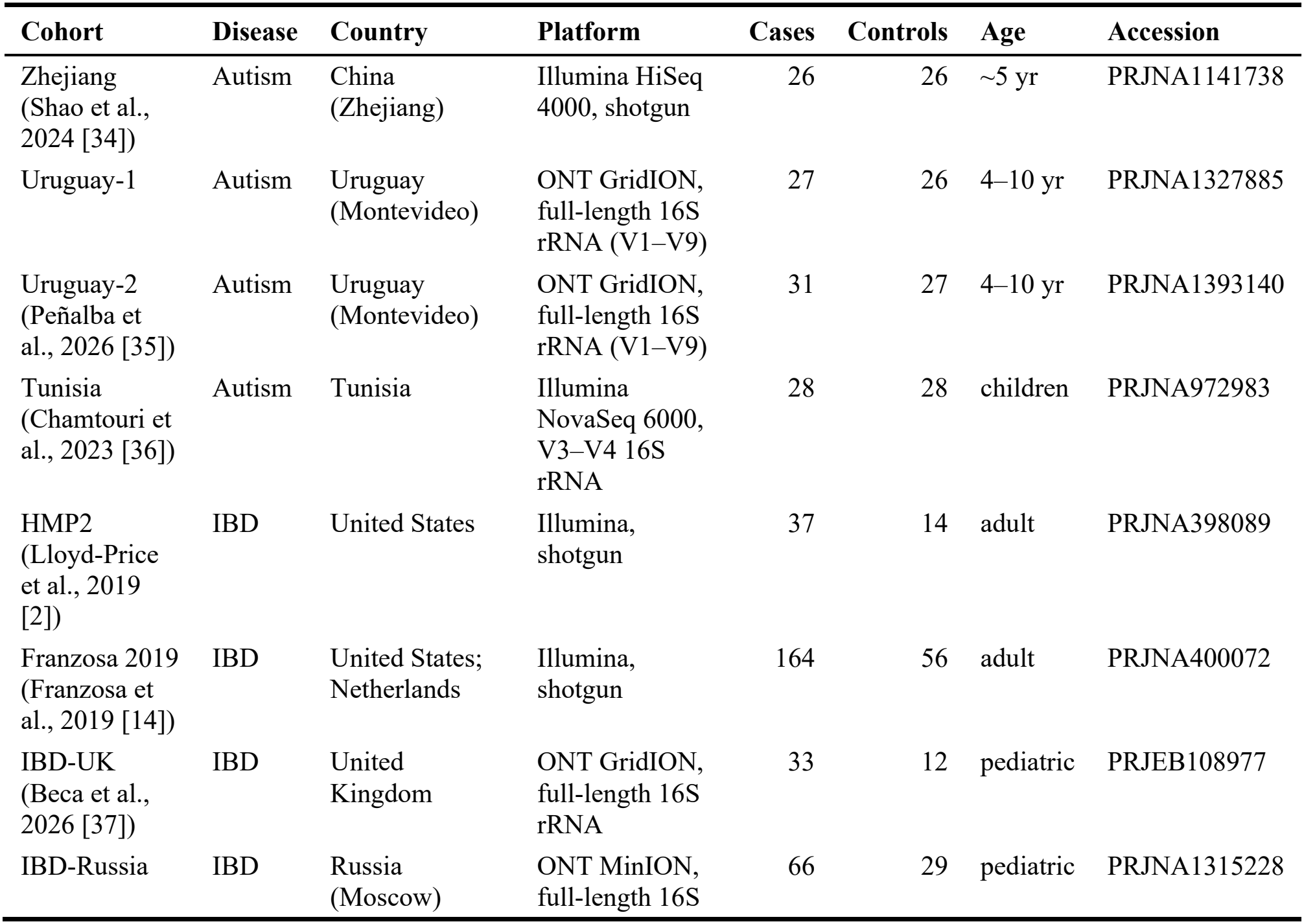
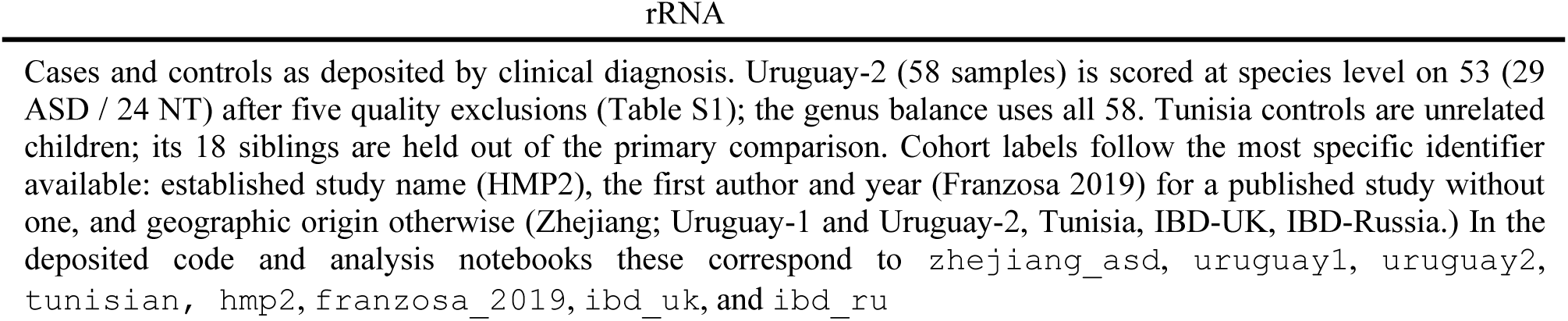
Characteristics of the eight independent case-control cohorts used to evaluate the autism and IBD signatures.

### Ethics Statement

This study used only publicly available sequence data; no new samples were collected, and no additional ethical approval or consent for participation was necessary. Ethical approvals have been reported for six of the eight primary studies. For the two unpublished deposits (Uruguay-1, Institut Pasteur de Montevideo; IBD-Russia, Lopukhin Federal Research and Clinical Center), approval was obtained by the respective depositing institutions. Raw sequencing reads were used for six of the eight cohorts: Zhejiang, Uruguay-1, Uruguay-2, Tunisia, IBD-UK, and IBD-Russia. For the two cohorts (HMP2 and Franzosa 2019) published taxonomic profiles were utilized. No key identifiers linking samples to individuals were deposited or retained by the authors.

### Literature Corpus Construction

PubMed was the sole bibliographic database queried for studies of the human gut microbiome, as it indexes the majority of journals that publish studies on human microbiome sequencing. We did not utilize any other databases or grey literature for the initial collection of data. A total of 63 queries were executed, organized by condition: autism (8 queries), IBD (13), Crohn’s (14), UC (14), and healthy controls (14 queries). Each query combined three groups of terms using “AND”: gut microbiome terms, disease or population, and sequencing or method terms. All groups used title/abstract words ([tiab]) and, for the disease terms, MeSH headings. Every query ended with a shared exclusion list. The full query strings are available in **Data file S1**, and the four searches that built negative control panels (Parkinson’s disease, irritable bowel syndrome (IBS), Alzheimer’s disease, amyotrophic lateral sclerosis (ALS); 39 queries) detailed in **Data file S2**. No method-specific query (shotgun, 16S rRNA amplicon-, or generic sequencing) returned additional autism records beyond those already retrieved, and no autism query reached the maximum retrieval limit. Publication date was restricted to 2020 and onward, as species-level shotgun profiles are rarely available in earlier studies. Each query was limited to a maximum of 300 records (with one exception, described below), and the searches were conducted between May 13 and June 14, 2026.

The screening did not involve any human reviewer, and the records were collected and de-duplicated programmatically using a script called `deduplicator.py`, based on the DOI or, in cases where a DOI was not available, on a normalized title or URL hash. This process reduced the total number of records from all queries to 4,239 paper-search records after within-search de-duplication, resulting in 3,543 distinct papers, and a final corpus of 2,090 papers. Exclusion terms such as “systematic reviews”, “meta-analyses”, “animal studies”, and “pregnancy-related studies” were embedded as NOT clauses in each query. Records were written to one spreadsheet per disease search, with progress checkpointed after each query to allow for resumption of interrupted runs. Each record included bibliographic metadata, DOI, abstract, and, where available, full text (limited to 40,000 characters). Of the 2,090 distinct papers, 63% were obtained as full text from PubMed Central, ∼2% through Unpaywall PDFs, and the remaining 35% provided only abstracts.

The screening process was based on three alternative criteria, any one of which would allow a record to be admitted: a) a sequencing term, b) a bacterial species name, or c) the title contained a disease term and a microbiome term. The second criterion relied on the NCBI Taxonomy database, which was downloaded via E-utilities (using the query `Bacteria[subtree] AND genus [Rank])` and cached locally. This database included 5,796 genera and 5,974 species epithets, supplemented by a curated seed list of 32 common gut genera along with two higher taxonomic ranks. At the detection step, if a specific epithet was absent from our curated list of 1,504 gut species names, it was mapped to its closest listed entry when the similarity ratio was at least 0.82 and the genus had five or more listed species. The final corpus sizes for each disease were as follows: autism (191 papers), IBD (1,142), Crohn’s (259), UC (431), and healthy controls (603 papers) (**Figure S1** for details). While some of the disease categories overlap (IBD ∩ UC: 329 papers; IBD ∩ Crohn’s: 174; Crohn’s ∩ UC: 58), autism appears to be mostly independent from the IBD categories, with only four papers found in other disease categories, and only two of those shared with the IBD groups. Next, we utilized the controls corpus to create a healthy control signature; notably, only 10 out of the 603 papers appeared in searches for disease studies. The limit of 300 records was the default setting and reflected PubMed’s own reverse-chronological ordering by entry date. The IBD search retrieved 4,464 records over 13 queries, exceeding the 300-record cap, and the lack of preserved retrieval settings leaves uncertainty regarding whether any IBD query was truncated.

### Large Language Model-assisted Association

After records were collected and organized, each paper’s full text or abstract was processed using LLM, Claude Sonnet 4.6 (Anthropic), to extract associations between bacterial species and diseases. This was the only stage in the pipeline that used a language model; every other stage was deterministic (**Table 2**). The species list served as input to the model as part of the API prompt, rather than its output. The prompt provided pre-extracted passages that mentioned each species identified during screening, instructing the model to use only these passages to determine a direction and return a verbatim quote, thereby minimizing the risk of generating incorrect information. Consequently, recall is constrained by the taxonomy screening, rather than the model.

**Table 2.** Stages of the signature-building, validation pipeline, and use of LLM.

| **Stage** | **Method** | **LLM** |
|---|---|---|
| PubMed search and retrieval | E-utilities via search_queries.py, scraper | No |
| De-duplication | deduplicator.py — DOI / title / URL hash | No |
| Screening gate | processor.py — keyword + NCBI Taxonomy matching | No |
| Association extraction | enrich_associations.py → Anthropic API | Yes: Claude Sonnet 4.6 |
| Signature construction, scoring, statistics | deterministic Python | No |

Passages were gathered by the`_extract_species_context` function in `enrich_associations.py` (the main API query script). This involved collecting up to six excerpts of ±500 characters surrounding mentions of each recorded species or its genus (two excerpts for species when a paper mentioned more than 20 species, and one for papers that named more than 40), all within the first 40,000 characters of text. The extraction process shifted the focus from individual papers to species-paper association. The four disease searches resulted a total of 10,763 association records, of which 1,901 (17.7%) were directional, consisting of 995 positive and 906 negative associations. The label “`not_in_study`” (3,221 records), indicated by the model or the pipeline, marks a species mentioned in a paper but not included in its disease cohort (e.g., as part of a citation). Additionally, the label “`not_processed_no_species`” (2,850), assigned solely by the pipeline, indicates records that mentioned only a genus, which were skipped for the API query, because the extraction was targeted species-level results.

Each bacterial species record in the disease searches was assigned one of eleven labels: `not_in_study, not_processed_abstract_only, not_processed_no_species, not_processed_review, increased_post_intervention, decreased_post_intervention, unclear, mixed, no_change, positive_association`, and `negative_association`. A species without any collected passage was labeled as ‘not_in_study’ by the calling script. If a passage is collected, but the species was mentioned in another part of the paper (cited in another study, in the background or methods, etc.) and not as a measured result, then the model assigns the label `not_in_study`. However, if a species is measured in the study but does not have a control-vs-case result, then it is labeled `unclear` instead of `not_in_study`. Species with a high count of either “`increased_post_intervention`” or “`decreased_post_intervention`” were dropped before ranking because they came from studies that measured a treatment response rather than from case-versus-control comparisons. We used only `positive_association` and `negative_association` records to build biomarker signatures; the other nine labels were used to create an audit trail explaining why a record did not receive a directional call (definitions and counts provided in **Table S2**).

For the controls queries, we used the same template for the processing labels, but the last five labels were replaced with a presence status: variable, common, dominant, rare, and absent. Additional fields were extracted for future use, such as the actual association quote from the text, effect size or statistics (if any), confidence (of the model regarding the association), a brief paper summary, comparison groups, study type, and the study age cohort. No temperature was set, so the API default was used, and each paper was only passed through once, with an output limit of 4,096 to 16,384 tokens depending on the number of species. Responses were cached with the attached prompt hash and model identifier; this allowed re-runs to re-use the stored passage-window text extractions without re-querying (and incurring additional API cost) the model. There are approximately 5.33 association records (species named) per paper, with 10,763 records across the 2,021 papers from the four disease searches (1,495 distinct papers), ensuring that species names were viewed in a shared context rather than independently per record.

The API request prompt underwent revisions during the extraction of associations. There are seven prompt versions in the caches: two for the disease-mode associations and five for the control-mode associations, and every cached extraction has its prompt hash saved along with it. Text is only preserved for one version: 8c61cea6, with 475 of 2,156 extractions, or 22 % of the total. The other six prompt versions generated the other 78 % or 1,681 extractions, and their text was not retained; the prompt hash identified as 0d4b6adb, accounted for 1,221 (or 56.6%). The model identifier claude-sonnet-4-6 (complete identifier, no dated variant) was recorded with all 2,156 extractions. Of these, 2,062 extractions were produced in extraction runs dated May 13, 14, 15, 19, and 20, and June 12 and 14, 2026; 14 were re-extracted on October 11, 2026, after DOI corrections; the remaining 80 (79 were healthy control extractions that did not affect disease signatures) have no run date but were in the cache by June 22, 2026. These are the dates for extraction runs’ output files, as individual model call times were not stored. The model was restricted to passages that mentioned either the species or its genus and was required to quote these passages. Each directional association record includes a quote that identifies the species and reports the directional outcome. Independently of the manual review, quotes were automatically checked against the cached source text for every directional record with available source text: 87.2% matched (1,258 of 1,442 records), while an additional 459 records were excluded due to missing DOIs in their text cache. The preserved version of the prompt is provided in **Data file S3**.

A stratified random sample of directional records was manually checked. In this context, the record, not the paper, served as the sampling unit since it represents the unit of extraction. Each record links one species to a specific directional label, and the biomarker signatures are built from these records. The strata were defined by disease arm and the model’s stated confidence levels, which were categorized as low, moderate, or high. Records were drawn in two stages: first, 97 records were selected, followed by an additional 50 focused on IBD, which constituted a larger percentage of the total extraction. In cases where a sentence reported results for several species, a separate record was created for each species, all containing the same verbatim sentence. The review assessed whether the quoted sentence supported the direction assigned by the model. Of 147 records, 14 were excluded as not judgeable based on the quote, while a blind rater evaluated 133. The agreement rate was 64.5% (95% CI 55.3 – 73.7), weighted to account for stratum size. In 43 cases of disagreement, the reviewer found that the quote did not state a direction for the listed species; in only 6 instances did the model assign the opposite direction. The estimate should be considered conservative as it reflects a lower bound. The reviewer based the assessment solely on the quote without access to the full paper. Recall was not measured, because the review was restricted to records that the model had already extracted, and it could not identify any missed associations.

### Taxonomy Normalization

Taxonomy normalization addressed two types of discrepancies (see **Table S3)**: orthographic errors and inconsistent genus abbreviations; and taxonomic errors, where species had been formally reclassified (e.g. *Clostridium bartlettii*, which was transferred to *Intestinibacter* by Gerritsen et al. [*38*]. A single Python script applied both types of correction to both the scraped data and the names derived from extraction, ensuring that the two sources matched during signature construction. The matching process was exact rather than fuzzy, making normalization deterministic and auditable. Correction maps reconciled the variants to a curated local list obtained from the National Center for Biotechnology Information (NCBI) Taxonomy database (retrieved via E-utilities in June 2026). Out of 287 entries in the correction map and 44 taxonomic nomenclatural synonyms, 56 entries and 5 synonyms, respectively, were identified from the corpus. Finally, a generic word filter tested candidate names against a list of 275 barred epithets and removed additional 126 records spanning 35 distinct species names.

After normalization, duplicate records were removed to ensure that each species was counted only once per paper. The only exception was for five directional records in which a paper reported the same species under both its former and current names. For each set of duplicates, the first occurrence was retained, resulting in the merging 45 records across 20 distinct species. The merges were lossless when the labels were identical. In three pairs of labels, that did not match, the retained record was determined by the order of input rather than adjudication, and the discarded labels (`unclear`, `not_in_study`, and `increased_post_intervention`) were not included in the process of building signatures. In total, 297 changes were made across 25 files, affecting 101 distinct species names: 118 were renamed, 126 were removed, 45 were merged and 8 were reclassified. Every change was documented with an audit trail for per-change reason. All species counts reported here refer to unique canonicalized species and not to row counts.

### Signature Construction

Biomarker signatures were built using a framework with several parts: pooling, ensuring consistency, and calculating net scores. The gating phase involved establishing a paper floor, ranking the results, and setting caps. Association records were gathered for each species from all the queried papers, and we counted how many times each label was assigned. Consistency (C) was defined as the higher percentage between positive and negative counts, taken from the total number of papers that favored either side:

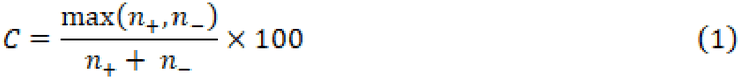

where n_+_ and n_-_ are the numbers of papers reporting a positive or negative association, respectively.

Net score, S, was then calculated by:

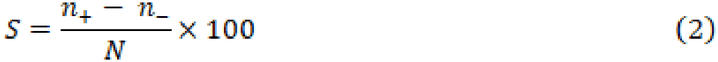

The net score also includes papers labeled as `no_change`, `mixed`, or `unclear` (in N, which stands for the total papers for the species). This means that a species can achieve 100% directional consistency but still have a low score; for instance, if three papers agree on a direction while ten report no direction, the net score would be 3 out of 13. Next, for pooled IBD, Crohn’s, and UC signatures, a species was considered reliable if its consistency was 70% or higher (by convention) and it had at least one paper indicating a directional finding. We also set a minimum number of papers for each disease based on the number of sources and association records retrieved: three papers for Crohn’s and UC, and five for pooled IBD. Due to the limited literature on autism, there was no minimum requirement; one directional mention was sufficient (**Figure 2**). Species with at least two directional papers and a consistency of 70% or more are classified as Tier A; the remaining species fall into Tier B. The 70% threshold was verified by counting the number of species that met thresholds ranging from 50% to 100% (**Table S4)**.

**Table 3.** Species counts and membership rules for the four literature-derived signatures.

| **Signature** | **Passed gate<br>(+ / −)** | **In signature** | **Positive association** | **Negative association** | **Membership rule** |
|---|---|---|---|---|---|
| Autism | — | 128 | 68 | 60 | ≥ 1 directional paper |
| Pooled IBD | 59<br>(27 / 32) | 57 | 26 | 31 | ≥ 5 papers, ≥ 70% consistency |
| Crohn's disease | 60<br>(31 / 29) | 30 | 15 | 15 | ≥ 3 papers, ≥ 70%, 15 per direction |
| Ulcerative colitis | 51<br>(25 / 26) | 30 | 15 | 15 | ≥ 3 papers, ≥ 70%, 15 per direction |

Counts are unique species after taxonomic canonicalization.
Passed gate: species meeting the paper floor and ≥ 70% consistency, before any cap. Crohn's disease and ulcerative colitis were then capped at 15 per direction; pooled IBD dropped two intervention-predominant species (*Bacteroides acidifaciens, Lactobacillus johnsonii*) and its cap of 50 per direction never bound.
Autism: no gate beyond admission; 70% consistency and a 2-paper floor define Tier A only; any species with a directional paper is admitted.

Species that passed the initial criteria (three papers for Crohn’s disease and UC, and five for pooled IBD) and met the 70% threshold were ranked based on their absolute net score, weighted by log_10_ of the paper count. Each direction was limited to a maximum of 15 species for Crohn’s disease and UC, resulting in a total of 30 species per subtype signature (**Table 3**). Among the 59 species that met the criteria for pooled IBD, two were excluded because their most frequent label indicated “`increased_post_intervention`”, leaving a total of 57 species. The overall cap of 50 per direction was not reached, so the final signature includes all the species that passed the criteria. Combined with the requirement of five papers described above, this makes it the most robust signature in the paper.

In the autism arm, the initial extraction identified 186 records across 40 papers as unclear. To verify if any directional calls were missed, we manually reviewed ten flagged papers, which contained 77 of these records; the remaining 109 records, found in 30 papers were not reviewed. We reclassified 40 unclear records (20 of them were assigned a specific direction) and added 19 associations that had been overlooked in the initial extraction, resulting in a total of 68 overrides. Species supported by a single directional paper were included and graded based on the depth of evidence, with a 70% threshold used to differentiate tiers. Tier A included 15 species, while Tier B comprised 113 species, yielding 128 unique species (68 with positive directional associations and 60 negative; **Table 3**). Additionally, 21 species with no definitive direction (11 tied and 10 lacking a directional record) were excluded from the signature.

Lastly, two additional variants were constructed for this study: a healthy-control variant that used its own queries rather than the disease-mode search, and excluded populations such as infants, neonates, preterm infant, and breast-fed individuals. This variant included 34 unique species, 10 in Tier A (≥ 4 papers, ≥ 75% consistency, and a |net| score of 25, and more) and 24 in Tier B (with at least 2 papers, 60% consistency or higher, and a |net| score of 15 or more). The effect-weighted variant aimed to differentiate Crohn’s disease from UC cases, as shared species between the two subtypes could result in overlapping effects. In this variant, each paper’s vote was weighted according to the magnitude of the reported change, when available (Equation 3). Species were included if they had an absolute weighted net score of 20 or higher, at least two directional records, and no maximum cap, resulting in 55 species for each subtype. Effect sizes were reported for only 68 out of 445 records for Crohn’s disease and 73 out of 387 UC records, so most votes were assigned the default weight. The species included in both effect-weighted signatures, with at least three directional records for each and an effect-weighted difference of at least 30, formed the four-species effect-weighted tier shown in **Figure 3b**. The other tiers in **Figure 3b** were derived from the two subtype signatures: species present in both with differing net scores (consistency, 5) and species found in only one subtype (subtype-specific species totaling 21). The five consistency species point in the same direction in Crohn’s and in UC, so they appear only as a logistic model.

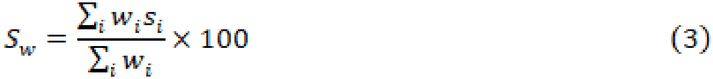

where wᵢ is the absolute log_2_ fold change reported in the paper, capped at 8 (or 1 if none was reported), and sᵢ is +1 or –1 indicating its direction.

Every signature used in the study, including the fitted panels and negative controls described in later sections, are detailed in **Table S5**, along with their construction and purpose.

### Validation Cohorts and Public Data Acquisition

We selected eight cohorts (**Table 1**) to validate the IBD and autism signatures: six were re-profiled from deposited raw reads (Zhejiang, Uruguay-1, Uruguay-2, Tunisia, IBD-UK and IBD-Russia), and two were reused from the authors’ published species tables (HMP2 and Franzosa 2019). Raw sequencing reads for the six re-profiled cohorts were obtained by accession from the European Nucleotide Archive (ENA) or the Sequence Read Archive (SRA). Case and control labels were derived from the public sample records of each cohort, including descriptions, disease attributes, or sample titles. However, for the Uruguay-2 cohort, the labels were provided by the study’s authors. Each cohort was also cross-referenced with the literature corpus before scoring.

### Sequence Processing and Taxonomic Profiling

For the four cohorts implementing Oxford Nanopore long read sequencing (Uruguay-1 and 2, IBD-UK and IBD-Russia), the raw reads were filtered by length and quality, then assigned to species and turned into per-sample relative abundances with EMU. The filter kept reads 1,000 – 2,000 bp with mean quality ≥ 10 (using chopper 0.13.0) and EMU 3.6.2 aligned each read to its reference database (rrnDB 5.10 and NCBI Taxonomy, March 2026). This process estimates per-sample species relative abundances using an expectation-maximization approach [*15*].

In the Zhejiang cohort, we subsampled 10,000,000 read pairs per sample from the raw shotgun reads using a fixed seed (seqtk 1.5, `sample -2 -s 42`). The reads were quality-trimmed and human reads were removed using KneadData 0.12.4 (Trimmomatic 0.40; Bowtie2 2.5.5 against GRCh38, `GRCh38_noalt_as`). Profiling was performed using MetaPhlAn 4.2.4 (database `mpa_vJan25_CHOCOPhlAnSGB_202503`). The HMP2 and Franzosa 2019 were originally also shotgun-sequenced, and we utilized their published profiles without re-processing the reads. HMP2 is a longitudinal study, and we selected one sample per person, specifically the earliest visit of each adult participant (n = 54). For the Tunisia cohort, which involved short-read 16S rRNA sequencing, the primers 341F/806R were removed using cutadapt 5.2. The reads were processed with DADA2 1.34.0 (R 4.4): with truncation lengths of 226/222, and maximum expected errors (`maxEE`) of 5/10, using pseudo-pooling. Additionally, quality scores from NovaSeq were handled with a monotonic error model (`enforce_monotonic`). Taxonomy was assigned against SILVA 138.1, trimmed to the amplicon and scored at the genus level. We used `maxEE` 5/10 because it kept more reads compared to 3/7. Raw sequencing depth per each cohort is provided in **Table S6**, reported as reads (nanopore cohorts) and read pairs (Illumina cohorts), with the separate cap before profiling. Depth is not available for two IBD cohorts, HMP2 and Franzosa 2019, because their species tables were used as published.

### Signature Scoring and Per-sample metrics

For each sample, we compared the abundance of every signature species present in the cohort’s table with the median abundance of that species observed in the healthy control group from the same cohort. The concordance score is defined as the percentage of decidable species whose deviations from the control median align with the trends reported in the literature. A species is considered decidable for a sample if its abundance differs from the control median; species that are equal to the median are excluded from the denominator.

The formula is given below:

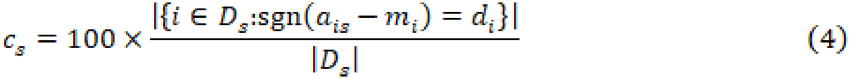

where *aᵢₛ* is the abundance of species *i* in sample *s*; *m*ᵢ is its median in the cohort’s controls; *d*ᵢ is its literature direction (+1 or −1); *D*ₛ is the set of signature species whose abundance differs from the control median, the “decidable” species.

In the IBD cohorts, each sample received a score calculated by taking the sum of the log abundances of signature species positively associated with the condition minus log abundances of the negatively associated species. For the sensitivity reported below, a sample was classified as a case when the sum was positive (L_s_ > 0), and the threshold was set at zero prior to the analysis and was not adjusted for any cohort. The same sum, computed under each subtype’s signature, is used to differentiate Crohn’s disease and UC signatures:

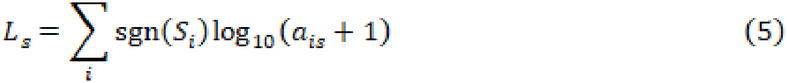

where *S*ᵢ is the net score of species *i* from **Equation 2**, and only its sign is used. The refined IBD panels and the genus-level comparisons were scored instead using the direction-concordance percentage (**Equation 4**), described before for autism arm. Then samples were ranked for AUROC based on the difference between two totals:

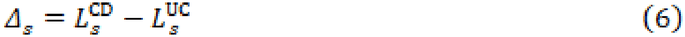

For the autism cohorts, a third score was used, a balance between the two directions of the 26-species autism literature panel, at genus level. This panel (14 positive and 12 negative associations; 17 genera; **Table S5**) is distinct from the 128-species signature of **Table 3**. The panel and the sample abundance table were both collapsed to genus level, and the score is the difference of the mean log abundances of the `positive_association` and `negative_association` genus sets, which is the log of the ratio of their geometric means as follows:

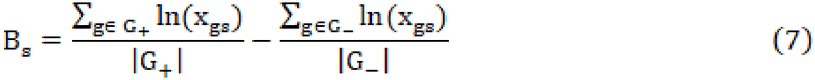

where *G*_+_ and *G*_-_ are the positive and negative-association genus sets, and *x*_gs_ is the abundance of genus *g* in sample *s* after zero replacement.

The balance is computed identically on every cohort and is invariant to library size, allowing inclusion of the Tunisia V3–V4 cohort, where genus is the highest resolution V3–V4 supports. Zeros were replaced multiplicatively before log transformation, preserving the ratios among non-zero parts, unlike a flat pseudocount [*39*]. A genus whose species all point the same way joins one side of the balance; a genus with species in opposing directions joins both sides, contributing to both means rather than being assigned a direction it does not have, so nothing is discarded. Scores rank cases against controls, summarized by AUROC (see **Statistical Analysis** section).

### Feature Selection and Signature Refinement

The literature signatures were refined into smaller, data-driven panels using several machine learning techniques, including recursive feature elimination (RFE), a bootstrap-stability variation of RFE, and the least absolute shrinkage and selection operator (LASSO). We performed selection on one training cohort per arm: Uruguay-1 (27 ASD and 26 neurotypical individuals) using the 128-species autism signature, and HMP2 for the Crohn’s disease (30 species), UC (30 species), and pooled IBD (57 species) signatures. We used a performance-based RFE, which is similar to a greedy backward elimination method. In each round, the species whose removal yielded the highest AUROC score for the training cohort was eliminated. The elimination process stopped after three consecutive rounds without improvement or when a minimum of five species for autism and ten for IBD had been reached. The entire procedure was repeated on 100 bootstrap resamples of the training cohort. Species selected in at least 70% of the resamples were retained. Each resample’s panel was scored based on the samples that were left out (the out-of-bag, OOB, score).

In both groups, selection and scoring of the refined panels used the direction-concordance percentage. For the autism arm, LASSO was applied, fitting the model entirely on the Uruguay-1 cohort and testing it on the other cohorts. This involved using L1-penalized logistic regression on log10-transformed, standardized abundances of the signature species found in the cohort, with the penalty chosen through 5-fold cross-validation across 25 values to maximize AUROC. This process resulted in a 32-species panel with non-zero coefficients, where each species’ direction was determined by the sign of its coefficient. To prevent data leakage, both the selection and penalty choice were based solely on the training cohort. The cross-cohort logistic models presented in **Figure 3b** were developed using the HMP2 dataset and tested on the Franzosa 2019 data, and vice versa. Three feature sets were employed in this analysis: the consistency tier (5 species), the effect-weighted tier (4 species); and all species with ≥ 10% prevalence, which totaled 69 and 104 species, respectively.

To serve as a comparison without utilizing a literature panel, we applied L1-penalized logistic regression to each species with a prevalence of 10% or more in the discovery cohort (HMP2 for IBD, and Uruguay-1 for autism). The penalty was selected through cross-validation using only the discovery cohort and was then fixed. Each panel was evaluated solely on cohorts that were not included in the training set (Tunisia cohort at the genus level, and any species absent from a held-out cohort were assigned a score of zero abundance).

### Cross-disease Specificity and Controls

In both arms, we applied each disease’s signatures to the other’s cohorts: IBD signatures to the three autism cohorts, and autism signatures to the four IBD cohorts. Four non-target disease signatures (Parkinson’s, IBS, Alzheimer’s, and ALS) were used as negative controls in both arms. These four control panels were derived from the same analytical pipeline and utilized a 70% gating threshold, with lower minimum papers per species due to the smaller literature available for each condition. The cohorts detected different numbers of the 17 genera in the autism genus balance signature (17 Zhejiang, 16 Uruguay-1, 15 Uruguay-2, and 13 Tunisia), so we recalculated the balance for all four cohorts using only the 13 genera detected in Tunisia (13 of those same genera were detected in Zhejiang, Uruguay-1 detected 12 and Uruguay-2 detected 11), without modifications to the model. The paper, describing Zhejiang cohort, was part of the autism literature corpus and was the only source of directional association for two panel species (*Fusicatenibacter saccharivorans* and *Streptococcus mutans*). For a sensitivity analysis, both species were removed, the genus balance was re-built without them, and all four cohorts were re-evaluated. Four published panels from three studies [*31, 40–41*] were reconstructed based on the reported taxa and directions from each paper. These panels were scored using the same log-abundance sum as our IBD signatures (**Equation 5**) and represent lists of taxa, not their trained classifiers. Importantly, no panel was evaluated against a cohort from its originating study; therefore, the panels by Yu and Zheng were scored only on IBD-UK and IBD-Russia.

### Statistical Analysis

*Analysis hierarchy.* In the primary analysis, we evaluated four literature signatures without any cohort labels across eight different cohorts (four cohorts each for their respective arms). The autism genus balance was established using the Zhejiang cohort, making Tunisia its sole out-of-sample test. The secondary analysis focused on determining whether fitting the data to a specific cohort enhances transferability. This was explored using four methods: recursive feature elimination (RFE), a bootstrap-stability variant of RFE, LASSO, and a data-first comparator selected from the full feature space of a cohort. The fitted panels were trained on the HMP2 cohort (related to IBD) and, for autism, either on the Uruguay-1 cohort or in a subsequent refit on the Zhejiang cohort. These panels were then evaluated solely on cohorts that they had not been trained on.

*Scoring rules.* Scoring methods vary between arms but not within the cohorts of each arm. The IBD arm utilizes a signed log-abundance sum that is influenced by the magnitude of abundance. In contrast, the autism arm employs a direction-concordance percentage, which only considers whether a species is above or below the median of that cohort’s control, eliminating the need for comparability across different platforms. These scoring rules were also applied consistently to all four IBD cohorts.

*Performance and significance testing*. Performance is summarized using the AUROC, which indicates the probability that a randomly selected case scores higher than a randomly selected control; an AUROC of 0.5 indicates chance performance. For IBD case–control comparisons, the AUROCs are presented with 95% CIs derived from 1,000 stratified bootstrap resamples (calculated using the 2.5th and 97.5th percentiles). The autism genus-balance AUROCs are displayed alongside their permutation null band. Significance was determined using a permutation null method based on 1,000 shuffles, with a one-sided p-value calculated since each signature predicts a specific direction. The p-value formula is (k + 1)/(1,000 + 1), where k is the count of shuffled AUROCs that are equal to or above the observed value. For the IBD log-sum scores and genus balance, the case and control labels were shuffled. In the case of the autism concordance scores, the directions reported in the literature were shuffled across species to test whether these directions outperform random directions for the same species. In the search across 36 different autism constructions per cohort, labels were shuffled for every construction, yielding a p-value of k/1,000. The case-versus-control p-values for the main signatures (see **Figure 3a** and **Tables S7** and S**8**) represent uncorrected permutation p-values.

Two AUROCs were compared using a two-sided DeLong test for correlated ROC curves, specifically evaluating the differences between species-level and genus-level scoring, or between two different panels [*42*]. The 95% confidence interval for the shift from species to genus was derived from 5,000 stratified paired bootstrap resamples. The expected chance for split genera was determined through 10,000 random reshuffles of direction labels across a panel’s species, while keeping genus membership and the counts of positive and negative labels constant. Individual species were analyzed between cases and controls using a two-sided Mann–Whitney U test, and comparisons within sibling pairs were conducted using a Wilcoxon signed-rank test. P-values were adjusted within each cohort using the Benjamini–Hochberg procedure [*43*], with significance set at q < 0.05, unless otherwise noted (q < 0.10 for the within-genus analysis). Shannon diversity was compared using a two-sided Mann–Whitney U test, while community composition was assessed through PERMANOVA on Aitchison distance (which represents Euclidean distance on CLR-transformed abundances) with 999 permutations. This analysis was paired with a dispersion test based on sample distances from the group center to ensure that differences in spread are not misinterpreted as differences in location.

*Statistical size, software and reproducibility.* No statistical method was employed to determine the sample size. All cohorts were public and analyzed based on their deposited sizes, minus the exclusions noted in **Table S1**. The exclusion criteria were established in advance and were never applied based on diagnosis. Analyses were conducted using Python version 3.13.14 (with numpy 2.4.6, pandas 3.0.3, scipy 1.18.0, scikit-learn 1.9.0, and statsmodels 0.14.6) and R version 4.4 (DADA2 version 1.34.0). Random seeds were fixed and are documented in the deposited code.

## Results

### Study design pipeline

Five PubMed searches (on autism, IBD, Crohn’s disease, UC, and healthy controls, each combined with terms for associated bacterial species) returned 2,090 unique papers after de-duplication (Figure 1). Full text was obtained from PubMed Central (63%) and from open-access PDFs (2%), the remaining 35% are abstracts only (Figure S2). At least 1,940 (of 2,090 by DOI) papers stated a specific sequencing method in their study; of these, 1,012 (52%) used partial 16S rRNA amplicon, 360 (19%) explicitly reported shotgun metagenomics, a further 545 (28%) used the term ‘metagenomic’ without specifying the method, and only 23 (1%) were sequenced using full-length 16S rRNA sequencing. Because just over half of this literature relies on partial 16S rRNA amplicon sequencing, most of it resolves taxa to genus rather than species-level.

**Fig. 1.**
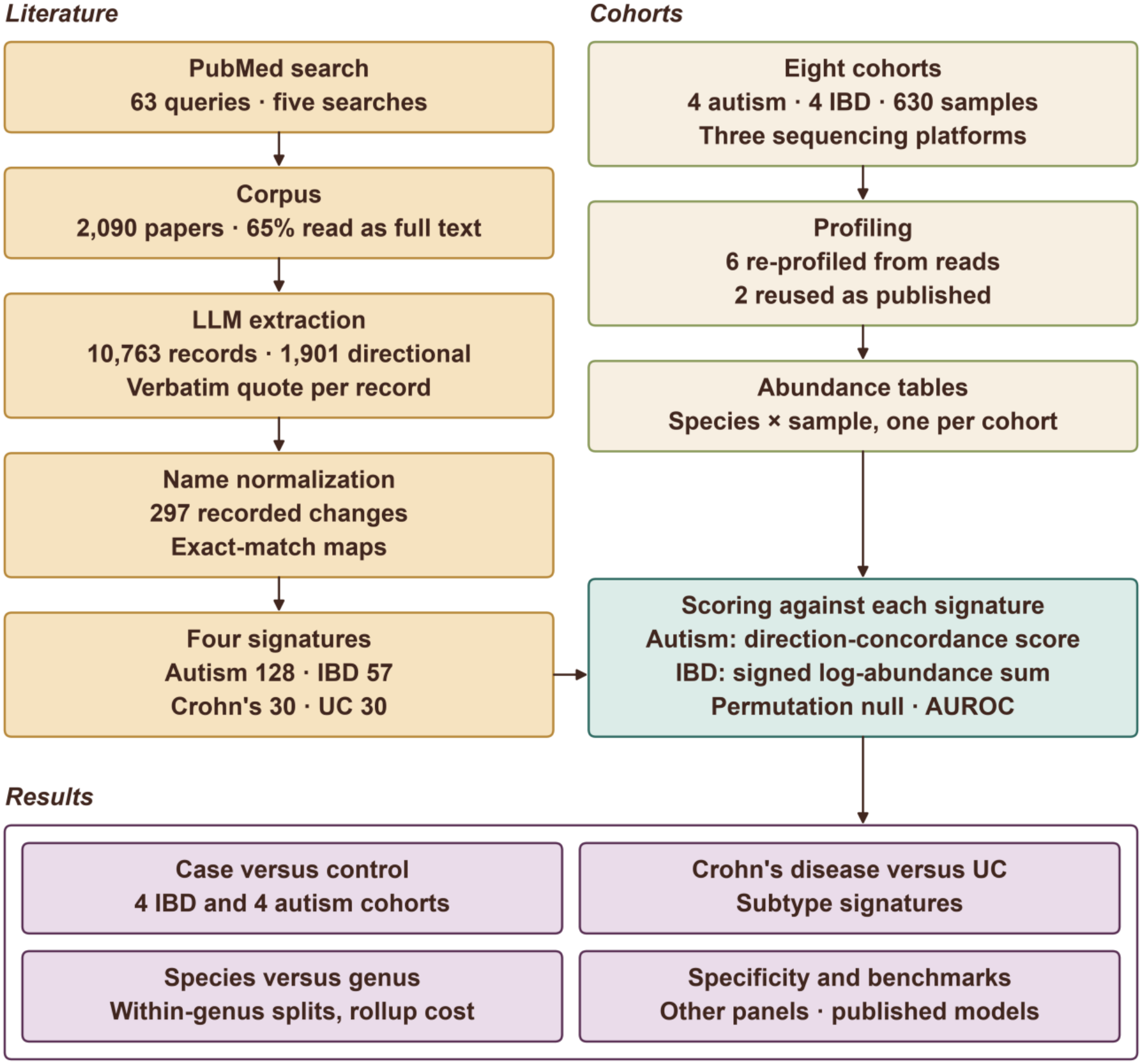
Study design. Construction and independent evaluation of species signatures derived from literature. Directional species-disease associations were extracted from published case-control studies (left column) and compiled into four literature-derived signatures. Eight independent cohorts (right column) underwent taxonomic profiling. Each signature was then scored on the relevant disease cohorts and compared against a permutation null hypothesis (n = 1,000 permutations), yielding four categories of outcomes (bottom). Cohort case-control labels were used solely for scoring purposes and did not influence the construction of signatures.

### Literature-derived species signatures for the four conditions

A total of 10,763 species-paper records were extracted from four disease queries. Among these, 1,901 records (17.7%) were sourced from 398 unique papers and contained directional labels: 995 records indicated a positive association, while 906 indicated a negative association. Each of these records includes the verbatim sentence it was derived from. The remaining 8,862 records include labels explaining why no direction was assigned, including 2,850 with no species-level results and 1,832 labeled as having unclear direction. The directional records were used to construct biomarker signatures, which were subsequently evaluated in independent cohorts across the four diseases.

There were four primary signatures identified: autism (128 species), IBD was a pooled signature comprising 57 unique species, whereas Crohn’s disease and UC signatures each comprised 30 species. The subtype signatures were not identical: Crohn’s disease shares 23 of the 30 species with pooled IBD, while the UC signature shares only 18 of its 30; all shared species showed the same direction of association in both signatures. The literature related to autism and IBD was largely distinct; the autism search yielded 191 papers, whereas the combined searches for three IBD types produced 1308 papers, with only two papers common to both fields. For the IBD arm, this count includes every paper reporting a species-level association, regardless of whether a direction of association was reported (e.g., *Peptostreptococcus stomatis*, there are five papers, three of which indicate a directional association as detailed in **Table S9)**.

The reliability of the literature signatures relies on two factors: the number of papers identified for each disease and the percentage of those papers that report species-level associations with a clear direction. For IBD, a species is included in a signature if it is mentioned in at least five papers for pooled IBD or three papers for Crohn’s disease and ulcerative colitis (UC), with at least 70% agreement on the directional calls. For autism, the minimum number of required papers was intentionally reduced to just one directional paper due to the smaller dataset (191 papers compared to 1,308 for IBD). As a result, 83% of the species in the autism signature are supported by a single directional paper, compared to only 4% for the IBD signature (**Figure 2**). We implemented this relaxed criterion to maintain enough species rather than for statistical reasons, balancing evidential depth per species with broader coverage. The autism signature was established before analyzing any cohort data, so its composition reflects the number of supporting papers per species rather than its discriminative performance. Autism signatures created using stricter thresholds of two or three directional papers, evaluated across all four cohorts, produced comparable or slightly higher AUROC values than the complete signature. (see **Table S10**).

The two arms therefore differ significantly in both size and depth of evidence. In the IBD arm, the literature panel included 130 species with directional calls. Out of these, 59 species met the criteria for the paper threshold and agreement gate, and 57 remained after removing two species that were primarily labeled from intervention studies. In the autism arm, the initial threshold of two directional papers would have only retained 22 species, so the threshold was adjusted to one, resulting in total of 128 species.

**Fig. 2.**
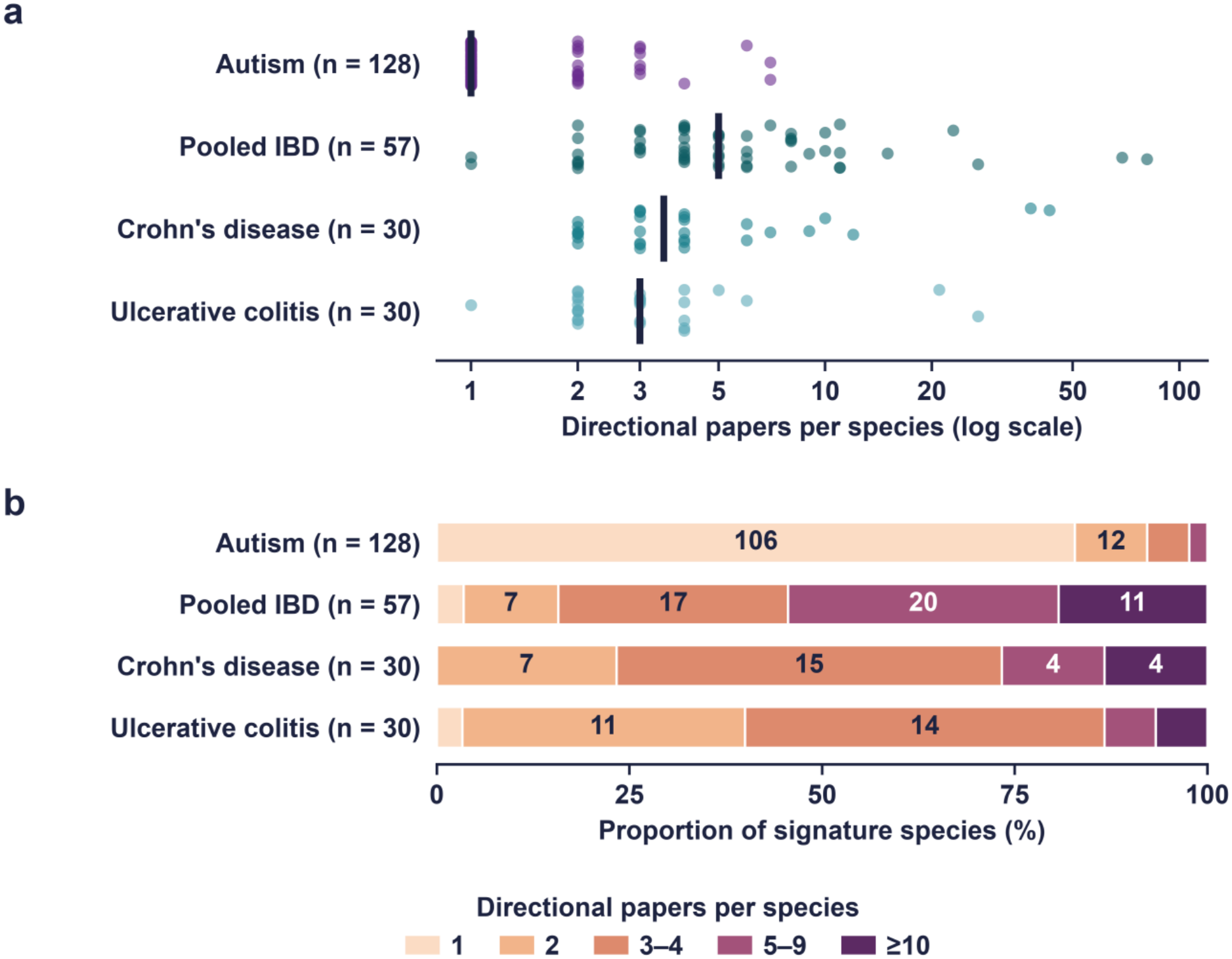
Depth of evidence behind each signature species. (**a)** Number of published reports assigning a direction (positive or negative association) to each species. Each dot is one species; log scale, and vertical bars mark the median (autism, 1; pooled IBD, 5; Crohn’s disease 3.5; ulcerative colitis, 3); (**b)** The same species grouped by number of directional papers. Species supported by a single directional paper make up 83% of the autism signature (106 of 128), 4% of the pooled IBD (2 of 57), none of the Crohn’s disease (0 of 30) and 3% of the ulcerative colitis (1 of 30).

### Independent evaluation cohorts

A total of eight cohorts were utilized, consisting of four for autism and four for the IBD, encompassing three sequencing approaches (shotgun metagenomics (n=3), ONT 16S rRNA sequencing (n=4), and Illumina V3-V4 16S rRNA sequencing (n=1)). These cohorts collectively contributed 630 scored samples, with 411 from IBD and 219 from autism, including both pediatric and adult patients. Six of the cohorts were re-profiled using publicly available raw reads, while two cohorts were scored based on previously published species tables. In six of the cohorts, the control groups were unrelated to the participants; however, the two Uruguayan cohorts included the cohabiting siblings of the patients as controls. The Tunisian cohort featured a mixed design: it included 28 unrelated controls for the primary analysis and 18 siblings that were held out. The two ONT IBD cohorts also varied in sequencing depth, with a maximum of 5,000 reads per sample for the IBD-Russia cohort and 10,000 reads for the IBD-UK cohort.

### IBD Signature results

The pooled 57-species signature for IBD showed AUROC scores ranging from 0.64 to 0.76 across four cohorts, surpassing the permutation null in three (see **Table S7**). The cohorts were derived from four countries and utilized two sequencing methods: shotgun sequencing (Franzosa 2019, AUROC 0.758, n = 220, p = 0.001; HMP2, AUROC 0.712, n = 51, p = 0.007) and ONT 16S rRNA sequencing (IBD-Russia, AUROC 0.635, n = 95, p = 0.012; IBD-UK, AUROC 0.649, n = 45, p = 0.056). The subtype signatures varied (see **Table S8**): the Crohn’s disease signature achieved scores between 0.64 and 0.78, surpassing its null value in all cohorts except IBD-UK (0.671, p = 0.055). In contrast, the UC signature only exceeded its null value in IBD-UK (0.729, p = 0.035) and remained near chance levels elsewhere (0.519–0.576). As panel size increased, AUROC rose in three of the four cohorts (11/46/57 species: HMP2, AUROC 0.614/0.676/0.712; Franzosa 2019, AUROC 0.620/0.712/0.758), but peaked at 46 species in IBD-UK (AUROC 0.664/0.677/0.649). Notably, an 11-species subset still achieved AUROC scores above 0.6 in three cohorts, indicating that while signature size contributes to discrimination, it is not the sole factor. AUROC is used here as a population-level ranking statistic rather than evidence of diagnostic utility. At a fixed per-sample threshold, sensitivity varied from 0.09 to 0.64. Specificity was at least 0.92 in 12 out of the 16 signature-cohort combinations, suggesting that the signatures rarely misclassified a control as a case. The exception was IBD-Russia, where sensitivity reached 0.64 but specificity dropped to 0.66; the Matthews correlation coefficient (0.27) was comparable to Franzosa 2019 (0.32), achieved at roughly half the sensitivity (see **Table S11**).

Across the three IBD-arm signatures, AUROC for cases vs. healthy controls ranged from 0.519 to 0.782 (**Figure 3a**). The pooled IBD and Crohn’s disease signatures exceeded its permutation null in three of the four cohorts, and the UC signature in one. However, none of the signatures could differentiate between Crohn’s disease and UC. Across the five cohort-signature combinations tested, the median AUROC for subtype discrimination was only 0.529, with a range of 0.355 to 0.663 (see **Figure 3b**). The comprehensive 30-species subtype signatures provided point estimates ranging from 0.464 to 0.651 across the four cohorts.

**Fig. 3.**
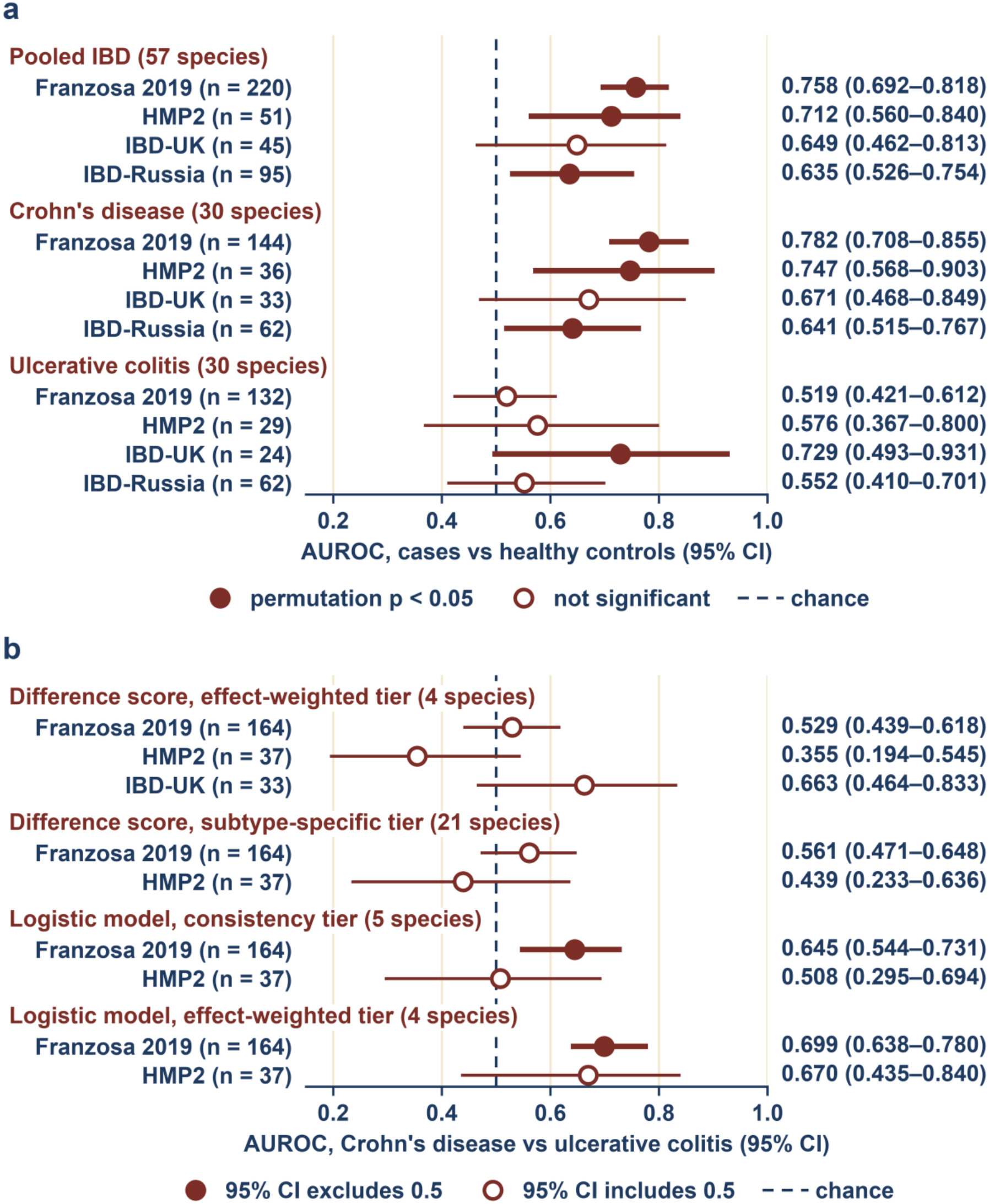
Discrimination by the IBD literature signatures in four independent cohorts. **(a)** AUROC for cases versus healthy controls for the pooled IBD, Crohn’s disease and ulcerative colitis signatures in each cohort. Filled circles indicate permutation p < 0.05 (n=1,000 permutations). (**b)** AUROC for Crohn’s disease versus ulcerative colitis for each signature, scored either as the difference of the two subtype scores or with a cross-cohort logistic model. Filled circles indicate a 95% CI that excludes 0.5. In both panels, horizontal lines are 95% bootstrap confidence intervals, and the dashed line marks chance (AUROC=0.5). Numbers in parentheses give the number of species in each signature.

Only the two small cross-cohort logistic models separated the subtypes beyond chance, and only when tested on the larger cohort, Franzosa 2019 (**Figure 3b**); the effect-weighted model scores higher (0.699) than the consistency model (0.645). The effect-weighted variant weights each paper’s vote by the size of the change it reported, so a paper reporting a four-fold drop outweighs another that only reports “higher abundance in Crohn’s disease”. Because it was designed to sharpen the contrast between subtypes, it was used for the Crohn’s disease versus UC comparison and not for the main case–control analysis. Its top-tier comprised four-species set (*Enterococcus faecium, Akkermansia muciniphila, Blautia obeum, Phocaeicola vulgatus*), and gave the highest point estimate in both shotgun cohorts (0.699 on Franzosa 2019 and 0.670 on HMP2, the latter not distinguishable from chance). The models using all 69 or 104 prevalent species panels did not separate the subtypes on either cohort.

We used recursive feature elimination (RFE) to test alternate variants of signatures, starting from the full literature signature list, then removing in each round the species whose loss cost least. While in-bag scores are circular and inflated, when we tested the RFE-based variants out-of-bag, medians gave a range of 0.65-0.73 AUROC scores; alternatively, blind transfers to the other three cohorts (two on a different sequencing platform) gave a range from 0.44 - 0.88. The paper reports the out-of-bag and blind transfer scores, never the in-bag scores, as they inflate the scores by 0.17 - 0.19 AUROC (**Figure S3**; **Table S12**). These scores use the direction-concordance percentage, on which the unrefined pooled signature scored 0.845, 0.746, 0.681 and 0.738 in Franzosa 2019, HMP2, IBD-UK and IBD-Russia, respectively. Compared against these unrefined scores, the refined panels were ahead in only 3 of 18 held-out comparisons (Crohn’s disease 0 of 6, UC 3 of 6, pooled IBD 0 of 6); in the end, refinement did not improve transfer.

The additional data-first comparator, selected from the full feature space of a discovery cohort, with no literature input, did not outperform the literature signature. In the IBD arm, it scored below the unrefined signature in all three held-out cohorts: 0.797 (L1 regression) against 0.845 (literature), 0.482 against 0.681, and 0.692 against 0.738. In the autism arm, the comparator’s confidence interval contained the literature signature’s AUROC in every held-out cohort, so the two could not be distinguished (**Table S13**).

### Autism Spectrum Disorder (ASD) Signature results

In the autism arm, no individual species survived false-discovery-rate correction in Zhejiang or either Uruguayan cohort; in Zhejiang the smallest q value was 0.204 (**Figure 4a**). When the same 26-species panel was collapsed to genus level, keeping each genus’s literature direction, the AUROC in Zhejiang rose by 0.17 and exceeded the permutation null, which the species-level panel had not. The genus-level panel scored 0.728 in Zhejiang (p = 0.005), 0.610 in Uruguay-1 (p = 0.095) and 0.608 in Uruguay-2 (p = 0.073) (**Figure 4b**).

**Fig. 4.**
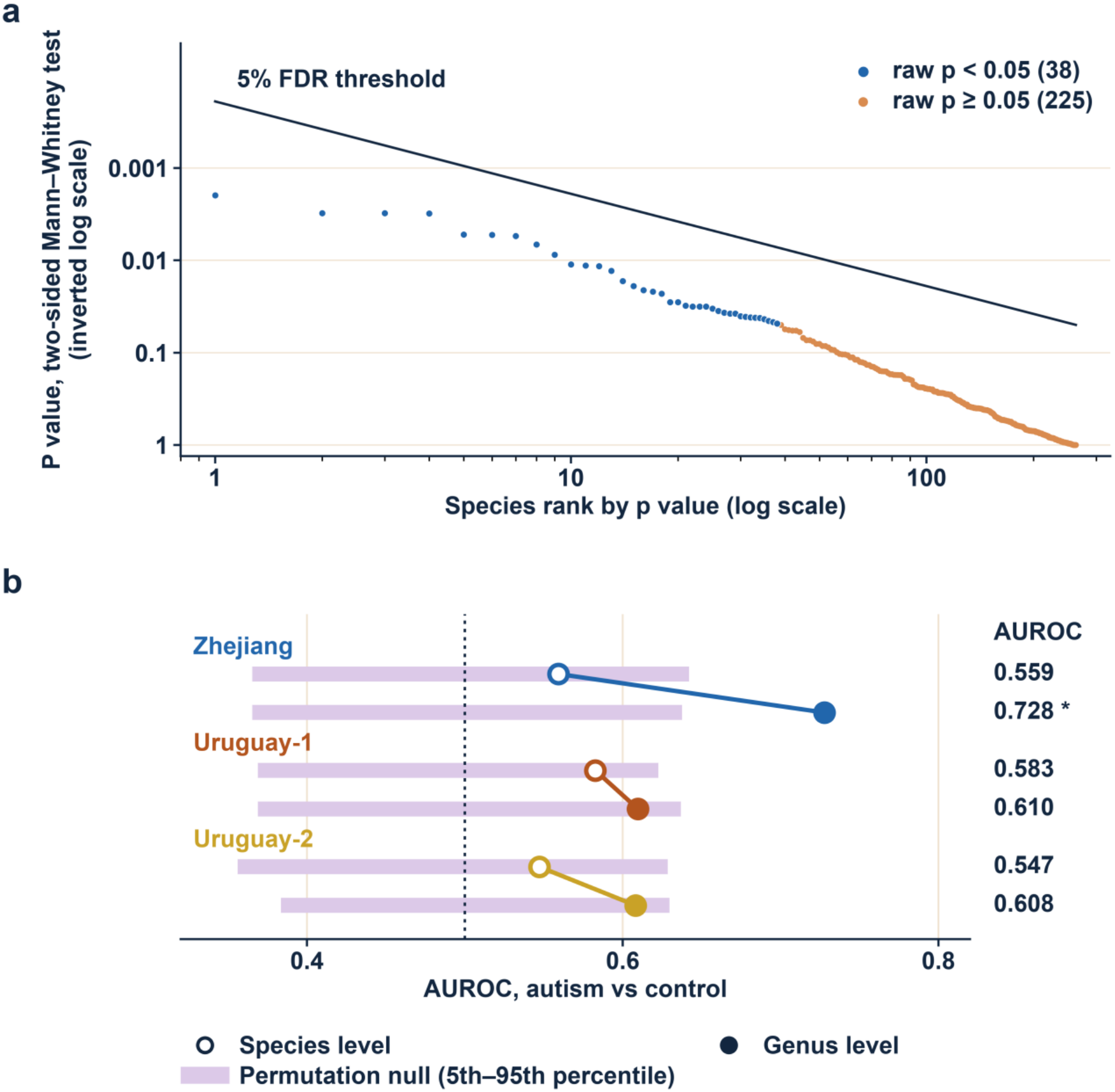
The 26-species autism panel scored at species and genus level in three cohorts. (**a)** All 263 species tested in the Zhejiang cohort, ranked by two-sided Mann–Whitney p value. The line marks the Benjamini-Hochberg 5% false-discovery threshold, which no species reached. (**b)** AUROC of the 26-species autism literature panel scored at species level (open circles) and genus level (filled circles) in each cohort. Shaded bars show the 5^th^ to 95^th^ percentile of the permutation null (n=1,000 permutations); asterisks mark uncorrected permutation p < 0.05.

The Tunisian cohort was sequenced using the V3–V4 amplicon, which identified only 12 of the 26 species (46%) in the panel but successfully resolved 13 of 17 genera (76%). Consequently, genus was the only taxonomic rank at which the panel could be effectively evaluated in this cohort. The genus balance was established before scoring the cohort and was assessed based on the 13 detected genera, achieving an AUROC of 0.690 (p = 0.009; a separate permutation run with the twelve constructions gave p = 0.005; see **Table S10**). When restricted to the same 13 genera, the genus balance scored 0.683 in the Zhejiang cohort (p = 0.013). However, it did not effectively differentiate cases from controls in either Uruguayan cohort, with scores of 0.523 in Uruguay-1 and 0.565 in Uruguay-2.

The source publications for the two validation cohorts were part of the autism corpus. The Zhejiang paper was the only one to provide a directional call for two panel species: *Fusicatenibacter saccharivorans* and *Streptococcus mutans*. Meanwhile, the Tunisian paper offered one directional call. As a result, we reconstructed the panel by removing the two species derived from the Zhejiang study. After these removals, the AUROC decreased in the Zhejiang cohort from 0.683 to 0.655, while it increased in the Tunisian cohort from 0.690 to 0.718.

Uruguay-2 was analyzed without prior knowledge of its outcome; the labels were provided by the authors afterward. The previously defined literature signatures were then validated against these true labels. Thirteen species-level signatures were constructed and tested against 1,000 permutation nulls, in the same manner as for Uruguay-1. Of these thirteen, two showed uncorrected p-values less than 0.05, while 0.65 would be expected by chance. However, applying the Benjamini-Hochberg procedure across the thirteen signatures resulted in none being significant, with the smallest q-value at 0.117. A LASSO panel selected based on Uruguay-1 did not outperform the best literature panel, scoring 0.598 compared to 0.657, even though it was fitted to a specific cohort. We also examined the healthy controls corpus to see whether it could help distinguish cases within the cohorts, but neither Uruguayan cohort significantly outperformed chance, scoring 0.553 for Uruguay-1 and 0.526 for Uruguay-2.

The performance estimates based on the cohort used for feature selection are overly optimistic. For instance, RFE on the Uruguay-1 data yielded an in-bag median AUROC of 0.822, but it dropped significantly to 0.428 out-of-bag. Nevertheless, the RFE panel developed from Uruguay-1 achieved an AUROC of 0.736 in Zhejiang. Conversely, both species-level panels - one recalibrated and the other literature-based - performed poorly in Tunisia, with AUROC scores of 0.436 and 0.371, respectively. This is likely due to the limitations of V3–V4 sequencing, which does not provide sufficient resolution to distinguish species. In contrast, the genus-level balance was transferable across different platforms (shotgun and V3–V4), populations (China and Tunisia), and laboratories. However, it performed poorly in both Uruguay-1 and Uruguay-2, despite both studies sharing the same platform, laboratory, population, and sibling-control design.

The detection results do not clarify the differences among the cohorts: they identified 17, 16, 15, and 13 genera from the panel, respectively, with Tunisia detecting the fewest but still outperforming both Uruguayan cohorts. The control design accounts for some of this discrepancy. When Tunisia’s 28 unrelated controls were replaced with its 18 held-out siblings, the AUROC decreased by 0.059 to 0.631. Although this value no longer surpassed the permutation null, it remained higher than the values for the Uruguayan cohorts (0.523 and 0.565).

In Zhejiang, species diversity and composition can be evaluated independently of the panel. The Shannon diversity index was lower in individuals with autism (p = 0.041). Additionally, PERMANOVA based on Aitchison distance showed significant differences in composition (p = 0.027, considering all 644 species), with no significant difference in dispersion between groups (p = 0.540). This suggests a shift in the groups’ location rather than their spread. Additionally, the panel scored 0.683 in Zhejiang but does not classify individual children.

**Fig. 5.**
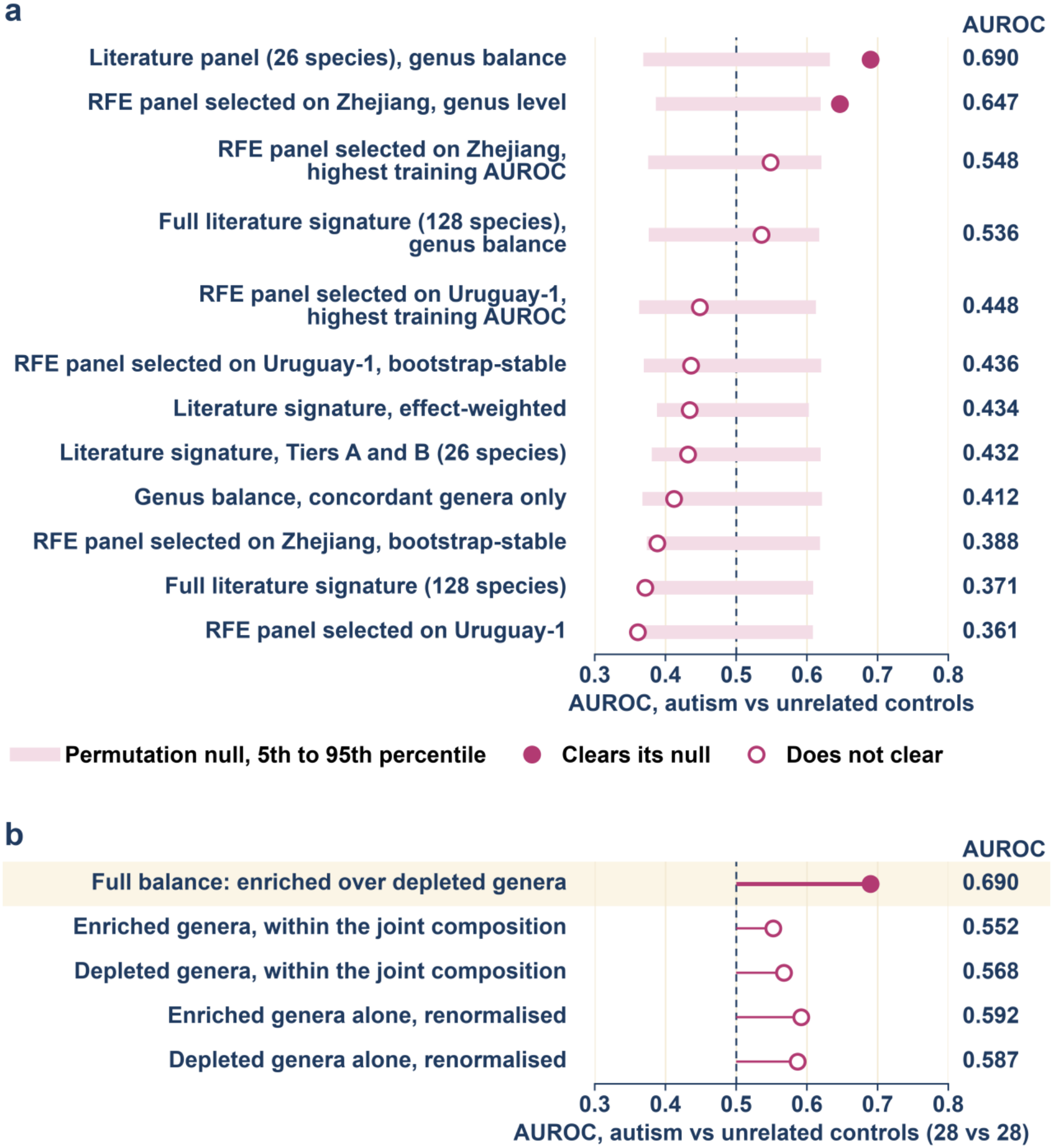
Autism constructions scored in the Tunisia cohort, and decomposition of the genus balance. (a) AUROC of all twelve constructions, each against its own permutation null (n=1,000 permutations). Bars span the 5^th^ to 95th percentile of each null; filled circles mark constructions that exceed it. Observed AUROCs ranged from 0.361 to 0.690. Two constructions exceeded their null: the 26-species autism panel scored as a genus balance (0.690, p = 0.005) and the recursive-feature-elimination panel refit on Zhejiang and scored at genus level (0.647, p = 0.022). (b) Decomposition of the genus balance. Rows show the full balance (enriched over depleted genera), each half scored within the joint composition, then each arm scored on its own composition. The panel comprises the 13 distinct genera detected in the Tunisia cohort (28 children with autism, 28 unrelated controls); two of them, *Bifidobacterium* and *Eubacterium*, contain species of both directions and so appear in both arms, giving 7 enriched and 8 depleted genera. Filled markers exceeded the permutation null (1,000 permutations); the dashed line marks chance (AUROC = 0.5).

In Tunisia cohort, twelve constructions were evaluated, but only two surpassed their permutation null (uncorrected) threshold. These were the genus balance, which had an AUROC of 0.690 with a p-value of 0.005, and a species panel refit based on Zhejiang cohort, scored at the genus level, with an AUROC of 0.647 and a p-value of 0.022. The other ten constructions scored between 0.36 and 0.55. The genus balance distinguished itself through the contrast between its two components, rather than through either component individually. When scored separately, the enriched arm yielded 0.592 and the depleted arm 0.587, while their joint composition scored 0.552 and 0.568—all of which were within the null range (see **Figure 5**). In total, fifteen genera showed significant differences between cases and controls in Tunisia (with a q-value of less than 0.10), but only six of these aligned with the expected directions based on existing literature.

Both Uruguayan cohorts utilize sibling controls and uncorrected permutation p-values. By replacing unrelated controls with cohabiting siblings while keeping the same platform, population, and panel, the AUROC for the Tunisia cohort fell by 0.059, from 0.690 to 0.631 (**Figure 6b**). This adjustment shifts the results from clearing the null hypothesis to failing to clear it. We used two-sided Wilcoxon signed rank to further evaluate these two cohorts, and no signature species differs between an autistic patient and their sibling after correction in either Uruguayan cohort. Uruguay-2’s source paper indicated no differences in diversity or composition (Shannon p = 0.7, PERMANOVA p = 0.28) and identified eight significant taxa through LEfSe analysis. Out of the eight LEfSe taxa identified, five lack representation in the 26-species panel (*Sellimonas, Coriobacteriales, Coprococcus, Sutterellaceae, Senegalimassilia*). Among the seven detected in Uruguay-1, two show similar trends in their direction, but none are statistically significant.

Working from the same laboratory, same pediatric population, same platform the two Uruguayan cohorts are the best possible pooling cohorts and yet every test for poolability failed. Among autism patients, which cohort they came from only explains 5.8% of the variation (PERMANOVA R^2^ = 0.058, p = 0.001). A model was able to tell which cohort an autism patient came from with an AUROC of 0.90 compared to detecting whether the patient was autistic (with our highest non-circular AUROC at 0.736; **Figure S4**).

**Fig. 6.**
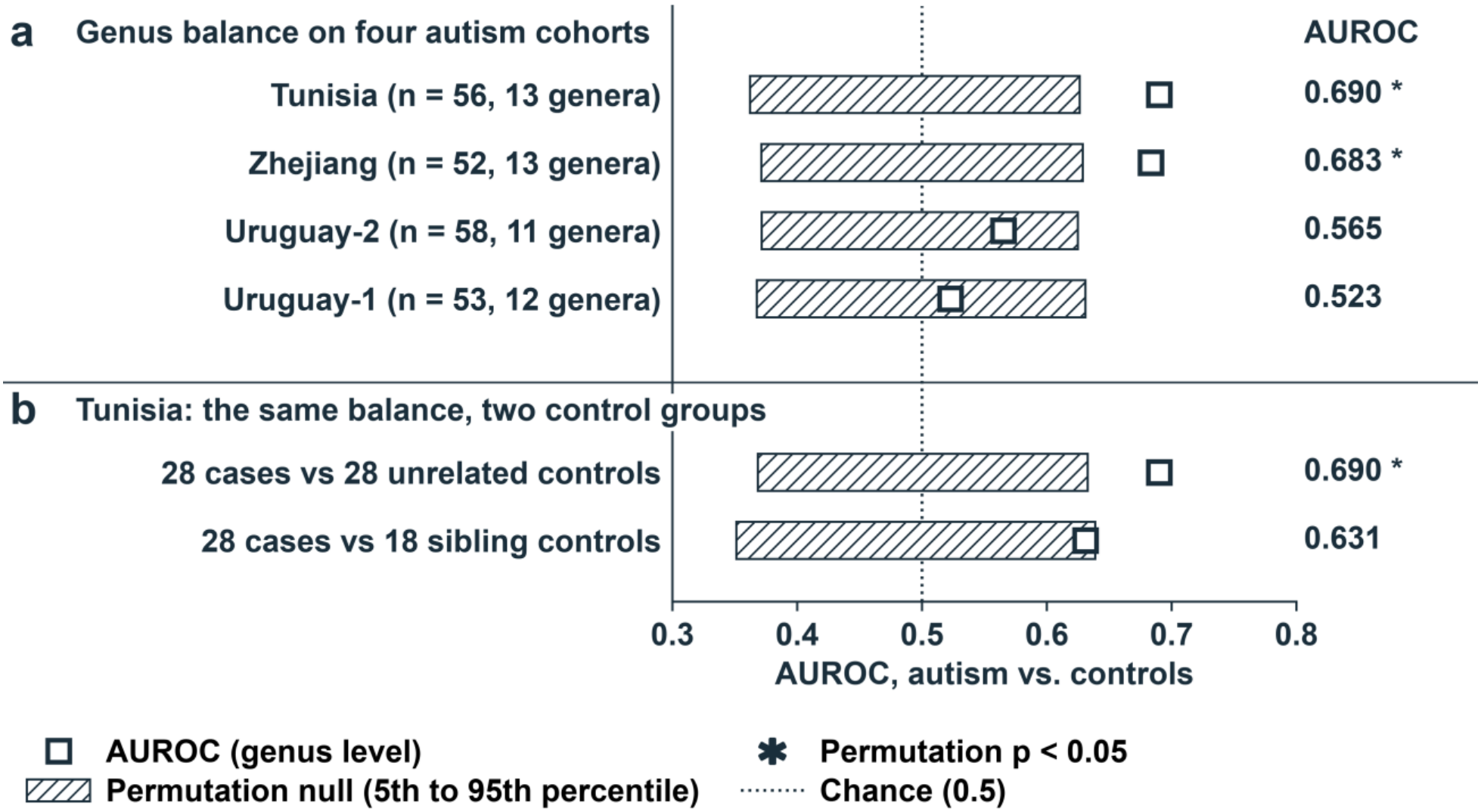
The autism genus balance across four cohorts and under two control designs. (**a)** Autism genus balance in four autism cohorts; squares are AUROC and hatched bars are the 5th to 95th percentile of the permutation null. (**b**) The Tunisia cohort scored against unrelated controls (0.690) and against sibling controls (0.631). Asterisks mark uncorrected one-sided permutation p < 0.05; the dotted line marks chance (AUROC = 0.5).

The two study arms differ in the same manner as their underlying literature. The IBD signature, which required at least five papers per species, successfully transfers to three out of four cohorts (**Figure 3a**). In contrast, the autism signature, in which 83% of species rest on a single paper, only transfers as a balance of genera and applies to only two out of four cohorts (Zhejiang 0.683, Tunisia 0.690) (**Figure 6a**).

### Within-Genus Discordance of Species-Level Associations

In both the IBD family and autism, we observed that multi-species genera often included species with conflicting trends in the literature. Specifically, 11 out of 25 genera in the 130-species IBD panel and 3 out of 7 in the 26-species autism panel displayed this phenomenon (see Figure 7a). In the case of IBD, there were fewer split genera than expected based on randomly shuffled directions (11 observed versus 18 expected; 95% confidence range: 14–22; p = 0.001). This indicates that congeneric species typically exhibit similar directional trends, though not consistently, as nearly half of the multi-species genera remained split. In the autism panel, the three split genera did not differ significantly from the expected four (expected range: 2–6), suggesting that the panel’s small size limits our ability to draw firm conclusions. When the autism panel is condensed to the genus level, 8 of the 26 species (31%) fell into genera where members showed discordant directions. This discordance is evident not just across the literature, but also within a single cohort. For example, in the Franzosa 2019 shotgun cohort, six genera displayed directionally discordant trends among the same patients: *Alistipes, Bifidobacterium, Blautia, Bacteroides, Mediterraneibacter, and Roseburia* (**Figure 7b**). In an illustrative example (**Figure 8b**), all eight *Bifidobacterium* species exceeded the 10% prevalence threshold. *B. longum* was found in 95% of the samples and shifted by - 0.18 log_2_ units (not significant, q = 0.32), whereas *B. breve* was present in 19% of samples and displayed a shift by + 10.38 log_2_ units (q = 0.018). The genus-level trend reflected that of the prevalent species.

**Fig. 7.**
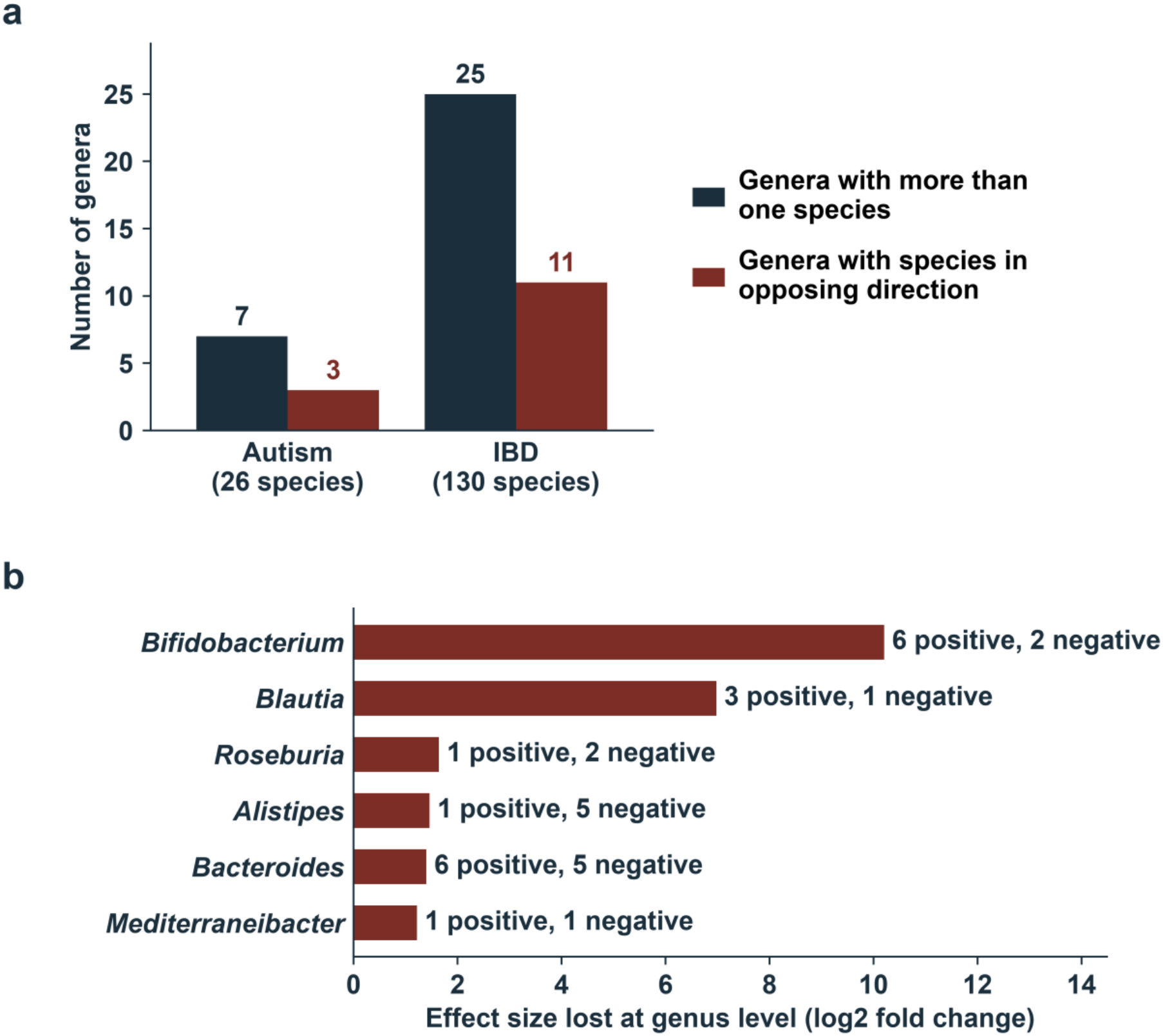
Species within one genus can disagree on direction. (**a)** Genera represented by more than one species in the IBD and autism literature panels (25 and 7, respectively), and the subset whose species carry opposing literature directions (11 and 3). (**b)** The six genera in the Franzosa 2019 shotgun cohort containing species significantly associated with disease in both directions (q < 0.10). Bars show the largest single-species effect minus the genus-level effect; the numbers beside each bar give the counts of positively and negatively associated species.

The value of a genus can be reversed, as seen with *Blautia*, which has an incorrect sign relative to its strongest species. It can also be canceled out, as with *Bifidobacterium*, which has a genus-level p-value of 0.68. Alternatively, the genus-level value can remain intact, as shown by *Alistipes* and *Roseburia*, where most species agree (**Figure 8**).

**Fig. 8.**
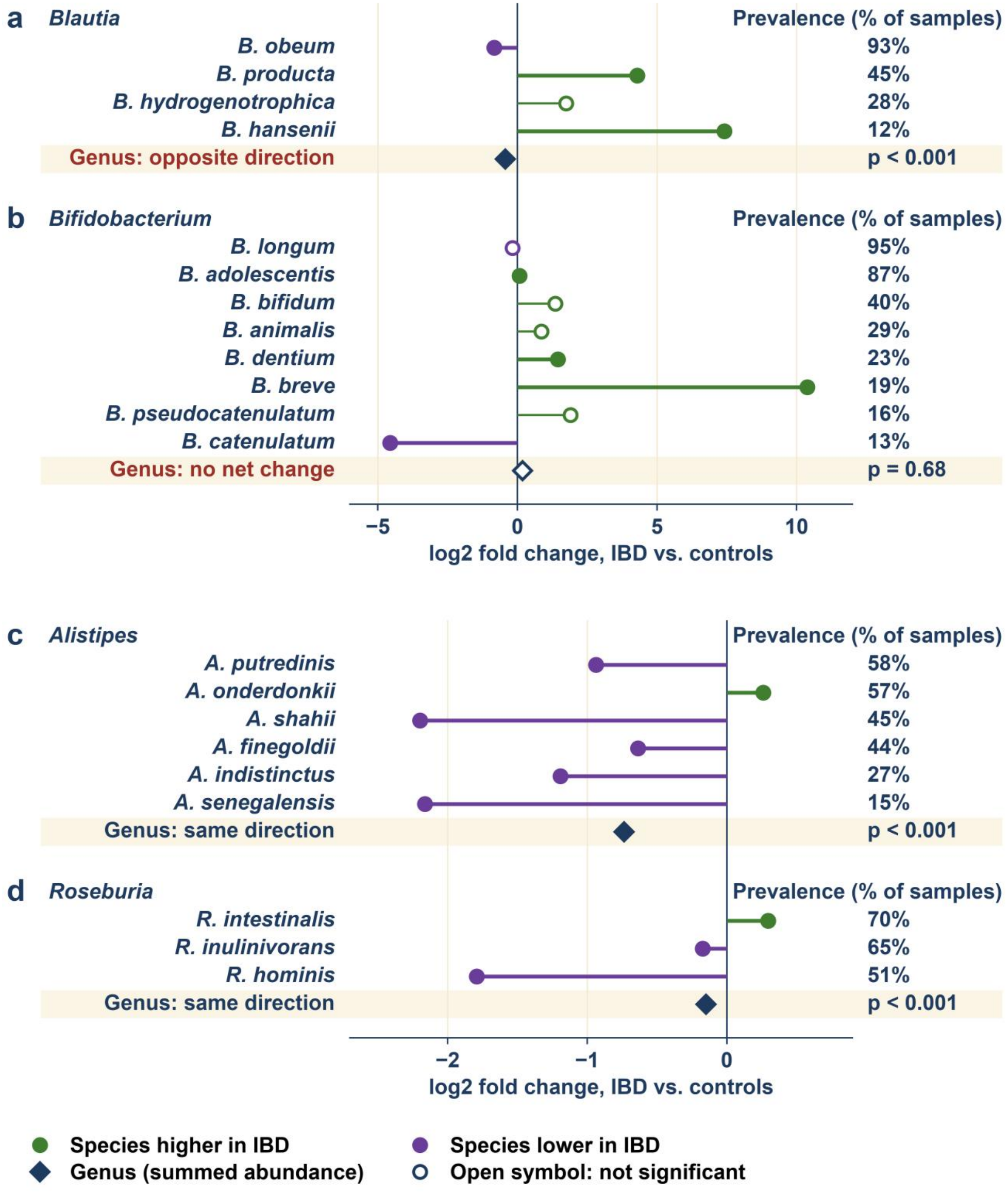
Four genera with discordant species in the Franzosa 2019 cohort. (**a)** *Blautia*; (**b)** *Bifidobacterium*; (**c)** *Alistipes*; (**d)** *Roseburia*. Circles are each species’ log2 fold change in mean abundance between IBD (n = 164) versus controls (n = 56); species are ordered by the share of samples carrying the species (right); filled circles, q < 0.10 (two-sided Mann-Whitney, Benjamini-Hochberg). Open circles, not significant. Diamonds are the same comparison on the summed abundance of the genus, with its Mann-Whitney p-value; filled diamonds mark p < 0.05.

*Bifidobacterium* exhibits conflicting associations in both IBD and autism, with disagreements found even at the species level. For instance, *B. bifidum* shows an age-dependent pattern in IBD, being more abundant in adults and less so in children. In contrast, *B. longum* and *B. pseudolongum* show consistent patterns across both IBD and autism. When the pooled IBD signature was analyzed at the genus level and evaluated for direction concordance, the AUROC was lower in three of four cohorts across both IBD platforms. Paired DeLong’s test found that none of the three reduced scores were statistically significant, with p-values of 0.061 for the Franzosa cohort, 0.52 for the IBD-UK cohort, and 0.83 for the HMP2 cohort. However, the AUROC increased in the fourth cohort, IBD-Russia, from 0.738 to 0.861 (p=0.005). This cohort used the same sequencing platform as the IBD-UK cohort (see **Figure S5a** and **Table S14**).

When we restricted our 97-species panel to the five genera named by Wu et al. (2020) [*44*], 10 species remained, of which only three were detected in the Zhejiang cohort. When collapsed to genus level, instead of being scored individually, they formed four genera because the two *Ruminococcus* spp. have opposite directions and cancel, and the AUROC score decreased by 0.20 (0.564 to 0.366).

Our 97-species panel selected by RFE on Uruguay-1 lost 0.26 AUROC by the same operation (0.677 to 0.413). The key comparison is the paired drop in performance within each panel, rather than the absolute performance of either panel. Both drops were found to be significant by DeLong’s test, with p = 0.043 for the five-genus subset and p = 0.005 for our 97-species panel (**Figure S5b**). This decrease pertains to the refitted 97-species panel based on the direction concordance score and differs from the 0.17 AUROC improvement observed in the 26-species literature panel, which was assessed based on a genus balance.

Species-level associations showed weak reproducibility. Agreement on direction between any two IBD cohorts ranged from 54.5% to 64.7%, only slightly above the 50% expected by chance. Additionally, the correlation of effect sizes was weak, with Spearman coefficients ranging from 0.018 to 0.45 (**Figure S6**). This indicates that any fixed signature at either taxonomic rank is constrained by variation between different cohorts.

### Cross-Disease Specificity Testing

The specificity matrix (**Figure S7a**) shows the IBD, Crohn’s disease and UC signatures did not effectively differentiate between the autism cohorts. In all nine signature-cohort combinations, AUROCs were between 0.467 and 0.613, with every confidence interval spanning 0.5. A reciprocal test produced similar results: the 26-species autism panel scored between 0.47 and 0.55 in both the HMP2 and IBD-UK cohorts, while the Uruguay-selected species panel scored at or below chance (0.41 to 0.50). Additionally, specificity was lower for the non-target disease signatures assessed in the IBD cohorts (**Figure S7b**). Out of the combinations tested, six scored above chance, and two significantly below it (ALS 0.369 and autism 0.319, both in the IBD-Russia cohort). Two factors likely contribute to these findings. First, there is significant overlap - 38% to 49% of the species in the four comparison-diseases signatures are also present in the IBD panel. Thus, these combinations are tested in a shared subset, rather than an independent signature. Second, effect size matters: the community shift in IBD is substantial enough for a partial species match to be detected. In contrast, the smaller shift observed in autism leaves less for an overlapping panel to identify.

Parkinson’s queries fetched only 152 papers and generated 816 species rows, of which the model retained 207 rows from 36 distinct papers with directional associations with the species names (132 `positive_association` and 75 `negative_association` records). Consequently, the paper threshold for this panel was established at two, compared to five for IBD and one for autism. As a result, 43% of Parkinson’s panel relies on a single directional paper, and no species within it reaches false discovery rate (FDR) significance. The Parkinson’s signature comprises 46 species, more than any other panel in the study, of which 21 species are shared with the IBD signature. Of these, 14 species exhibit the same directional response as in IBD, while 7 show an opposite direction. So, although nearly half of the Parkinson’s panel overlaps with IBD, it has the lowest directional agreement among panels, tying with ALS (**Table S15)**. When evaluated head-to-head using DeLong’s test on the same patient samples, the IBD signature significantly outperformed all five other disease panels in the Franzosa 2019 study and three out of five in the IBD-Russia cohort. Over 20 comparisons, the IBD panel was significantly better in eight instances, all of which survived the Benjamini–Hochberg correction (**Figure S7b**), and no other panel was found to be significantly superior. On the autism front, neither the IBD, Crohn’s disease, nor ulcerative colitis (UC) panels successfully distinguished autism from healthy controls across any of the three autism cohorts, with AUROC values ranging from 0.467 to 0.613. Each confidence interval extends 0.14 to 0.17 below its point estimate, indicating that an AUROC of approximately 0.65 would have been necessary for detection. The highest AUROC recorded was 0.613, which falls short of this threshold.

### Comparison with Published Classifiers

We compared our results with other published autism classifiers, four of which reported higher AUROC scores ranging from 0.74 to 0.78 *[30, 44, 45*, which reports two cohorts]. However, not all these figures are based on out-of-sample data. For instance, the values reported by Peralta-Marzal et al. [*45*] come from classifiers that were cross-validated within each validation cohort. Additionally, the leave-one-dataset-out median reported by Li et al. [*46*] across six 16S rRNA cohorts was 0.60. However, none of these studies tested whether a signature fitted on one sequencing platform transfers to another.

Our highest score from a construction that did not involve Zhejiang’s labels was 0.736. This score came from a signature fitted on Uruguay-1 and tested in Zhejiang. This transfer crosses both a continent and a sequencing platform, surpassing the 0.60 reported by Li et al. [*46*]. The genus balance achieved a score of 0.728 in Zhejiang, but it was specifically selected for that cohort (**Table S16**). For this reason, we consider 0.736 as our benchmarking figure (refer to **Figure 9a**). In their study, Morton et al. [*30*] pooled 1,193 samples into a single classifier and reported an area under the receiver operating characteristic curve (AUROC) of 0.78. This score is lower than their results within the cohort, and their three sibling-matched cohorts scored even lower, at 0.69, 0.46, and 0.38, respectively. In the Tunisian cohort, we measured that cost directly, obtaining scores of 0.690 against unrelated controls and 0.631 against siblings, which mirrors the design of both Uruguayan cohorts.

We evaluated the IBD pooled signature against published IBD classifiers that distinguish between IBD and healthy controls. Our pooled signature scores range from 0.635 for the IBD-Russia cohort to 0.758 for the Franzosa 2019 study (**Figure 9b**). The six published comparator values come from four different studies: Akiyama et al. [*47*] reported scores for three external cohorts (0.90 for the US, 0.75 for the Netherlands, and 0.62 for Spain), the Franzosa et al. [*14*] model yielded a score of 0.86, Zheng et al. [*31*] reported a score of 0.81, and Li et al. [*46*] had a score of 0.77. Notably, our pooled signature scores overlap with the published comparators rather than separating from them, with our highest score surpassing the lowest published comparator. However, our scores include confidence intervals, while the published figures are single point estimates. Additionally, this comparison is not fully independent since four of the six published scores were derived from the HMP2 or Franzosa 2019 datasets — specifically, those from Franzosa’s own study, as well as Zheng’s, Akiyama’s US cohort, and Akiyama’s Netherlands cohort. The only clearly independent comparator is Akiyama’s Spain cohort, which scored 0.62. This value aligns closely with our lowest score of 0.635 for the IBD-Russia cohort.

**Fig. 9.**
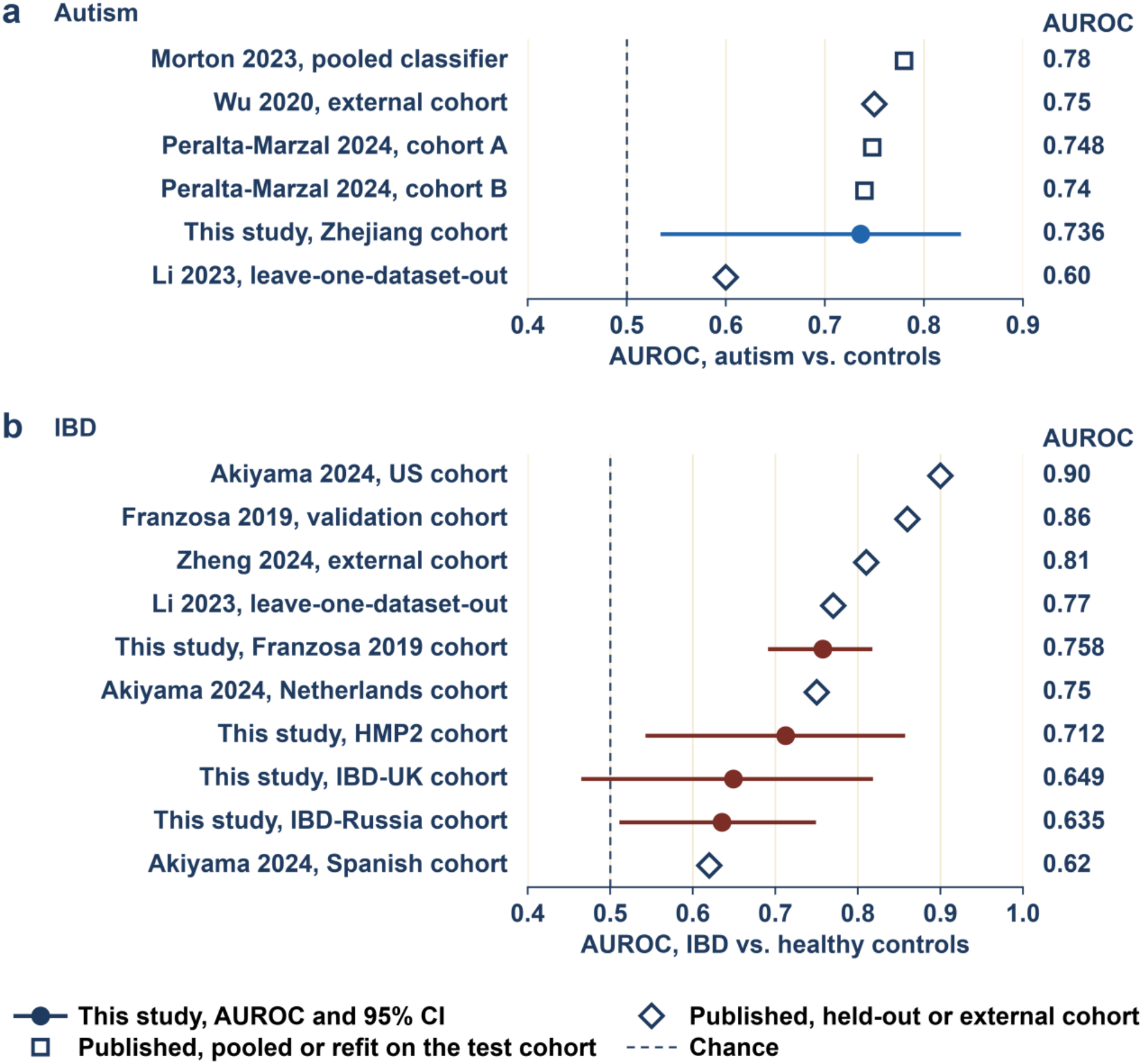
AUROCs from this study alongside published classifiers. (**a)** Autism versus controls: the species panel selected on Uruguay-1 and scored on Zhejiang, shown with five published values. (**b)** IBD versus healthy controls: the pooled literature signature scored on four cohorts, shown with six published values. Rows are ordered by AUROC. Filled circles, this study, with 95% bootstrap confidence intervals; open diamonds, published values from a held-out or external cohort; open squares, published values from a pooled classifier or one refit on the test cohort. The dashed line marks chance (AUROC = 0.5). Published values are point estimates from each study’s own cohorts.

We also reconstructed four published panels from three studies and scored them using the same samples and scoring rules as our signatures, resulting in ten direct comparisons (**Table S17**). In nine of these comparisons, the literature-derived signature, which was created without any cohort data, was statistically indistinguishable from the panels derived from patient cohorts. In the tenth comparison, it scored higher, with a value of 0.641 compared to 0.417 for the nine-species Crohn’s disease panel developed by Zheng et al. in the IBD-Russia study (p = 0.0006). This difference remains significant even after correcting for multiple comparisons across the ten analyses. However, these comparisons involved small sample sizes, with as few as 12 cases in one group, so they may have missed moderate differences. Therefore, the results indicate that the signature was not inferior given the available precision, but they do not confirm equivalence.

## Discussion

Over the last decade, text-mining tools have made it progressively easier to organize microbiome studies. Many unique published pipelines have integrated language models and other natural language processing (NLP) techniques to identify associations between microbes and their effects. Early steps at categorizing the vast number of studies involved manual curation, as in BugSigDB [*48*], and named-entity recognition (NER) techniques to automatically annotate publications, as in PubTator [*49*]. More recent systems utilize advanced large language models such as MINERVA [*27*], which has categorized over 129,719 publications into a searchable knowledge graph database of disease-microbe associations. These catalogs make the literature more accessible and help researchers identify complex microbe-disease connections that have previously hindered diagnosis and treatment. On the data side, Manghi et al. [50] uniformly reprocessed 22,710 metagenomes from 94 studies to derive reproducible microbe-disease associations. Whereas they focused on standardizing raw data, our project aims to achieve the same goal from a different angle, by standardizing published claims. They also noted that Africa, South America, and Eastern Europe are underrepresented in public metagenomic data; four of the eight cohorts scored here come from those regions. Our pipeline also goes a step further than cataloging these associations; we aim not only to catalog them but also to move beyond hypothesis generation by attempting independent validation on real cases. Unlike these resources, our pipeline tests panels in independent cohorts, and identifies those that hold and those that fail to replicate.

This previous work has three significant limitations: manual curation does not scale; rule-based extraction often misses contextual nuances; and catalogs derived from LLMs have been evaluated based on at most one patient cohort without a comparative null model. We assessed our literature signatures across eight cohorts and two diseases, totaling 630 samples, and evaluated every signature against a permutation-based null model. Microbiome research is unevenly distributed across diseases, limiting the available evidence for less-studied conditions. For instance, we compared IBD, which has a robust body of sequencing literature, with autism, where 83% of signature species relied on a single directional paper, compared with 4% for IBD. Much of the existing literature also reports results only at the genus level, which can obscure important species-level changes where different species within a genus may vary in response. Automated extraction can be scaled to any disease with a sufficiently extensive literature base, and the validation process can be adapted accordingly. However, this approach carries its own risks: LLM extraction can generate confident statements without sufficient support from the source, a limitation Münch et al. [*51*] also noted, finding that models sometimes provided answers without any foundational text. To mitigate this risk, we required the model to rely only on passages retrieved from each paper and to supply a supporting sentence for every identified association. 87.2% of these quotes were automatically matched to the source text and are available for manual review. While this process reduces risk, it cannot eliminate it. Additionally, all records were extracted using a single model; as models evolve rapidly [*51*], a different model might assign some labels differently.

Literature extracted by LLMs is limited to what the studies report. Short-read amplicon sequencing typically focuses on one or two variable regions of the 16S rRNA gene, which generally allows for taxonomic resolution only at the genus level. In contrast, long-read sequencing platforms analyze the entire gene, enabling more precise species-level identification [*7, 15, 52*]. Consequently, the findings rely heavily on shotgun metagenomic studies, which can resolve species and identify taxa often overlooked by amplicon sequencing [*53–54*]. We aimed to develop a pipeline that searches, filters, identifies, and collects disease associations to help construct a unique signature that captures the overall landscape of each disease. This approach highlights key species in the case microbiome that may indicate potential diagnostic or preventive strategies. By using diverse sequenced cohorts for each disease, ensuring comparable study designs, and integrating various machine learning techniques and models, we successfully conducted extensive validation on independent cohorts at a lower cost than manual curation. The pipeline revealed distinct patterns and connections between several diseases and microbial abundance, suggesting new areas of focus for future research in this field.

In constructing the signatures, we observed that inconsistent trends among species within the same genus were common rather than exceptional. Specifically, species showed opposing published associations in 11 of 25 multi-species genera in IBD and in 3 of 7 genera related to autism. The impact of collapsing data to the genus level was not uniform. In terms of the direction-concordance score, the AUROC decreased at the genus level in three out of the four IBD cohorts—although none were statistically significant—showing values of 0.845 to 0.805 in the Franzosa 2019 cohort, 0.681 to 0.635 in IBD-UK, and 0.746 to 0.735 in HMP2. Conversely, in the fourth cohort, IBD-Russia, the AUROC value increased significantly from 0.738 to 0.861. This variation may reflect that genus-level metrics are influenced more by the most prevalent species than by those with the strongest effects. For instance, in the Franzosa 2019 cohort, six out of eight *Bifidobacterium* species were positively associated with disease, while two were negatively associated. *B. longum* was present in 95% of samples but showed minimal change, while *B. breve*, present in only 19% of samples, showed the most significant shift in the genus, increasing by +10.38 log2 units. As a result, the genus shifted by only -0.18 (p = 0.68) because the dominant species masked the signal from the less abundant ones. Notably, all eight species exceeded the 10% prevalence threshold, with the lowest prevalence being 12.7%, indicating that the loss of signal is not merely an artifact of this threshold.

Internal and external validation processes can yield different results, so it is essential to compare them when reporting findings. For intestinal diseases, Li and colleagues [*46*] found a mean intra-cohort AUROC of 0.811 and a mean external AUROC of 0.73. In contrast, Zheng and co-authors [*31*] reported an internal validation AUROC of 0.91, with an external AUROC of 0.81 for IBD. In colorectal cancer, Piccinno and collaborators [*55*] reported an average AUROC of 0.87 within a specific dataset and 0.72 when a classifier trained on one dataset was tested on another. Our pooled IBD signature, evaluated across four cohorts, achieved AUROC values ranging from 0.64 to 0.76 in three of the four cohorts, placing our findings at or below the previously mentioned between-dataset range. Importantly, our literature-derived IBD signatures include no internally fitted scores that could inflate results. Instead, we constructed them using published feature extractions and contextual information, avoiding the optimism gap observed in earlier studies, except for a minor overlap in cohorts quantified in the Results section. When we developed signature variants, we employed feature selection within the dataset and assessed out-of-bag performance using bootstrap methods. This provided a more rigorous comparison, resulting in a selection optimism of 0.17–0.19 AUROC. All figures reported in this paper are based on out-of-bag or blind-transfer values.

When we collected benchmarking results for both disease arms, we asked different questions for each group: for autism, it assessed whether a literature-based panel could be effectively transferred across sequencing platforms; for IBD, it evaluated how the signature compared to existing published classifiers. The panel selected from Uruguay-1, which utilized full-length nanopore 16S rRNA sequencing, scored 0.736 in Zhejiang (which used Illumina shotgun sequencing; its data did not contribute to the initial selection). It scored 0.450 in Uruguay-2 and 0.436 in Tunisia, with both results falling within their null bands. Therefore, only one of the three transfers was successful. One of the two unsuccessful transfers, Uruguay-2, was generated on the same platform and in the same laboratory as the discovery data, indicating that the platform change does not account for the failures. Full-length 16S rRNA sequencing was effective in recovering a species-level signal where the literature was comprehensive, though this occurred in only one of the two cohorts: the IBD signature was significantly above its null in IBD-Russia (0.635), but not in IBD-UK (0.649, p = 0.056; **Table S7**). Neither autism cohort using nanopore sequencing surpassed its null threshold at either rank; the genus balance scores were 0.610 in Uruguay-1 and 0.608 in Uruguay-2 (**Table S10**).

The choice of controls can significantly affect the perceived performance of a microbiome signature. Morton et al. [*30*] reported an AUROC of 0.78 across age- and sex-matched cohorts. However, this dropped to 0.69, 0.46, and 0.38 in three sibling-matched cohorts, which also differed in population and laboratory settings. In the Tunisian cohort, we isolated the effect of specific variables while maintaining consistency in platform, population, and analysis panel. Here, the genus balance scored 0.690 against unrelated controls (p = 0.005) and 0.631 against siblings (p = 0.059). This suggests that part of what is reported as a disease signal in unrelated-control studies can be attributed to household and family background. In the IBD arm, a signature constructed entirely from published reports, without access to patient data, scored between 0.635 and 0.758 across four independent cohorts. These values are lower than those reported by Zheng et al. [*31*] and Gao et al. [*56*] (0.89), where a Crohn’s disease model was assessed using a leave-one-cohort-out method) and are close to the external performance reported by Li et al. [*46*] (0.77 for intestinal diseases). Since both the published models and our evaluation utilized the HMP2 and Franzosa 2019 datasets, we compared the panels side by side on the same cohorts. In ten comparisons, the literature signature outperformed the published panel in five instances and underperformed in five. The only significant difference favored the literature panel (IBD-Russia: 0.641 vs. 0.417; p = 0.0006). Consequently, a panel developed without cohort data performed comparably to panels tailored to specific patient cohorts. However, these comparisons were small, with the smallest containing twelve cases and twelve controls, preventing any claims of equivalence or superior performance.

This study has several limitations. The signatures were constructed from published reports rather than directly measured abundances, introducing biases from the literature, particularly a tendency toward positive results and discrepancies across studies. Additionally, only 65% of full texts of the 2,090 source papers were available, and during a manual audit, the quoted sentence did not establish the assigned direction in 43 of 133 records. Consequently, some species-level entries rely on indirect evidence. The 36 autism constructions were scored on the same three cohorts. Still, only a few signatures survived multiple-comparison corrections, and only the Tunisia autism cohort was scored with a pre-fixed signature. Both disease arms were small, with as few as 12 cases in one IBD subgroup. Finally, the limited availability of suitable public cohorts is also a significant constraint, with only three shotgun and four long-read cohorts available.

Several developments would address these limitations. First, the literature coverage should be expanded and full texts retrieved for the papers currently represented only by abstracts, and searches should include databases beyond PubMed. Second, the extraction criteria should be tightened so that a statement about a genus, or about a different comparison group, is never recorded as evidence for a species-level association. Third, every extracted quotation should be automatically verified against the recorded species, direction of change and disease comparison, ideally by a second, independent model, with a manually annotated subset used to estimate precision and recall. Fourth, since sequencing data are compositional, an apparent increase in one taxon may indicate a decrease to others. Fifth, as shotgun and long-read sequencing become more widespread, more species-resolved cohorts will become available, allowing for the re-evaluation and refinement of these signatures. The pipeline has already been set up for 19 diseases, and for healthy controls. In addition to the four conditions analyzed here, the literature search has also been run for Parkinson’s disease, Alzheimer’s disease, amyotrophic lateral sclerosis, multiple sclerosis, schizophrenia, frontotemporal dementia, muscular dystrophy, Huntington’s disease, attention-deficit/hyperactivity disorder (ADHD), Lewy body dementia, myasthenia gravis, multiple system atrophy, glioma, meningioma, and irritable bowel syndrome. Six signatures already awaiting testing in relevant disease cohorts; the rest still need to be built. The pipeline can be rerun as new studies are published, allowing it to convert an accumulating body of literature into signatures that remain testable in independent cohorts.

## Conclusions

Large language models can now extract microbe-disease associations from scientific literature. However, previous efforts have resulted in knowledge bases that stopped at text benchmarks and curated databases. In this study, we utilized LLM to extract directional, species-level associations, converted them into disease signatures and evaluated in eight independent cohorts, without refitting the signatures or exposing patient data. The extent to which a signature transferred across cohorts depended on the depth of the supporting literature. The IBD signature successfully separated cases from controls across three of the four cohorts, achieving an AUROC ranging from 0.64 to 0.76. In the case of autism, where the available literature is less comprehensive, only the genus balance was able to distinguish between cases and controls, and this occurred in just two of the four cohorts, one being its selection cohort.

The important finding of this study is that species within the same genus frequently exhibit opposing disease associations, and this pattern is observed within a single cohort, not just across different studies. In the literature, 11 of 25 multi-species genera in the 130-species IBD panel and 3 of 7 in the 26-species autism panel were split, and six genera were significantly discordant within one shotgun cohort. Genus-level aggregation is therefore not a neutral simplification: the genus value defined by the most prevalent species, not the one with the largest effect, so a species-level signal may be preserved, cancelled or reversed. Collapsing our 97-species autism panel to genus level lowered AUROC by 0.26 (from 0.677 to 0.413).

These findings gain importance since next generation sequencing technology advances towards long-read sequencing. Full-length 16S rRNA long-read sequencing, used in four of our eight cohorts, and shotgun metagenomics make species-resolved profiling accessible goal. With further long-read sequencing development, species-level reporting and validation in independent cohorts should be established as a norm in microbiome biomarker research. The same approach can be extended to other conditions: signatures for Parkinson’s disease, Alzheimer’s disease and amyotrophic lateral sclerosis were already generated during this study and await testing in disease cohorts.

## Acknowledgments

General

The pipeline used Claude Sonnet 4.6 (Anthropic) to extract species-disease associations, as described in the Materials and Methods. The code for analysis, data retrieval, checking sources for numbers, figures and tables was assisted by Claude Code (Anthropic) as well as suggesting wording. The authors wrote the text, reviewed and tested all output, and they take full responsibility for the work. Special thank you to Peñalba and colleagues at the Institut Pasteur de Montevideo for providing the per-sample diagnostic labels for PRJNA1393140.

## Author contributions

A.V.G., P.S. and N.S.B. conceptualization. A.V.G. methodology, software, formal analysis, data curation, visualization, writing the original draft. A.A. methodology, formal analysis; E.F-K., P.H. and S.M.B. – conceptualization, methodology, writing and editing; P.S. and N.S.B. supervision, resources, writing review and editing. All authors read and approved the final manuscript.

## Funding

This research received no specific grant from any funding agency in the public, commercial, or not-for-profit sectors.

## Competing interests

The authors declare no competing interests.

## Data Availability

Per-sample diagnostic labels for PRJNA1393140 were obtained from the authors on request and are not publicly deposited. The accession numbers for other cohorts and their publicly available datasets are provided in **Table 1**. The code will be deposited with Zenodo under Gorelova, A. V. and its DOI added on publication. It will hold the pipeline from the literature search to validation (the search strings, the extraction scripts, the signature builders and the validation notebooks), and the one prompt template that produced deposited records (8c61cea6, 475 of 2,156 extractions). The templates for the other six hashes are not available. The repository runs on Python 3.13.

## Supplementary Materials

Figures S1 to S7, and Tables S1 to S17 are provided in a single supplementary Microsoft Word document. Data files S1 and S2 give full search strings for all 63 paper searches and the 39 off-target searches, including their run dates and the records returned. Data file S3 provides the preserved extraction prompt (version 8c61cea6) in a plain-text format. The completed STORMS checklist is provided as a separate supplementary Microsoft Excel file.

## Notes

### Competing Interest Statement

The authors have declared no competing interest.

